# Wjin1 interferes with the wound response and jasmonate biosynthesis in Arabidopsis and inhibits DEFECTIVE IN ANTHER DEHISCENCE 1

**DOI:** 10.64898/2026.12.21.775886

**Authors:** Sakil Mahmud, Miles D. Mayer, Leland J. Cseke, Stewart A. Morley, Xianjin Xu, Doug K. Allen, Walter Gassman, Xiaoqin Zou, Abraham J. Koo

## Abstract

- Jasmonates are induced by tissue damage and mediate diverse defense responses in plants. Here, we identified a small-molecule inhibitor of the wound response, named wound-induced jasmonate inhibitor 1 (wjin1).
- Wjin1 suppressed the wound-responsive marker gene expression and other wound-elicited responses regulated by the jasmonate pathway, and reduced resistance to *Spodoptera exigua* herbivory in Arabidopsis without noticeable changes to other major plant processes examined. RNA sequencing revealed that wjin1 inhibits the expression of many wound-responsive genes
- Wjin1 inhibited wound-elicited jasmonate accumulation in leaves without interfering with exogenous α-linolenic acid conversion to jasmonate, indicating inhibition upstream of the membrane hydrolysis step. The *in vitro* lipase activity of DEFECTIVE IN ANTHER DEHISCENCE 1 (DAD1) was inhibited by wjin1 at sub micromolar concentrations. Consistently, wjin1 treatment disrupted floral fertility. Structural features important for the wjin1-DAD1 interaction were inferred from molecular docking studies and site-directed mutagenesis.
- Given the strong inhibition of jasmonate production and the widely recognized redundancy of phospholipases, wjin1 likely targets multiple wound-activated lipases. Wjin1 thus serves as a useful chemical biology tool to study wound signaling and jasmonate biosynthesis.

## Introduction

Across kingdoms, fatty acid-derived signals function as important regulators of cell differentiation, immune responses, and tissue regeneration (Funk, 2001; Shah, 2005; Wasternack & Feussner, 2018). These signals can be generated as part of an organism’s normal developmental program or in response to external stimuli that damage cell membranes (Schmelz *et al*., 2003; Savchenko *et al*., 2014). In plants, tissue injury by insect herbivory or pathogen attacks activates defense pathways regulated by jasmonate, a collective term for jasmonic acid (JA) and its precursors and metabolic derivatives (Farmer & Ryan, 1992; Howe *et al*., 2018). Jasmonates exert a dominant influence on a wide array of plant metabolic, organogenetic, and growth responses geared toward defending against aggressors and optimizing plant fitness to maximize the probability of survival (Huot *et al*., 2014; Guo *et al*., 2018; Monte *et al*., 2018; Wasternack & Strnad, 2019).

These diverse outcomes result from genome-wide reprogramming of gene expression triggered by jasmonate perception through a nuclear receptor complex consisting of CORONATINE INSENSITIVE1 (COI1) which is an F-box protein component of the E3 ubiquitin ligase Skip1/Cullin/F-box protein (SCF^COI1^) and transcriptional repressors called JASMONATE ZIM-domain proteins (JAZs) (Chini *et al*., 2007; Thines *et al*., 2007; Yan *et al*., 2007; Browse, 2009; Yan *et al*., 2009; Hickman *et al*., 2017). JAZ proteins repress transcriptional activity of MYC2 and other transcription factors in conjunction with associated co-repressors and adaptors, such as TOPLESS and NOVEL INTERACTOR OF JAZ (NINJA) (Pauwels *et al*., 2010; Fernandez-Calvo *et al*., 2011; An *et al*., 2022). Jasmonate binding to COI1 and JAZ promotes its degradation, thereby derepressing the transcriptional activity of MYC2 and others (Katsir *et al*., 2008a). Among diverse derivatives, (3*R*,7*S*)-jasmonoyl-L-isoleucine (JA-Ile) (also called (+)-7-*iso*-JA-Ile) and other closely related amino acid conjugates are able to physically interact with JAZ and COI1 and are thus considered bioactive (Katsir *et al*., 2008b; Fonseca *et al*., 2009; Koo *et al*., 2014).

Due to their consequential effects, the cellular concentration of jasmonates must be tightly regulated. In unperturbed plants, jasmonate levels are low, but their levels rise within minutes in response to stresses, such as wounding (Chung *et al*., 2008; Glauser *et al*., 2008; Toyota *et al*., 2018). JA biosynthesis involves about twelve enzymes distributed across three subcellular compartments: the plastid, peroxisome, and cytosol (Wasternack & Hause, 2013; Koo, 2018), but the initial release of α-linolenic acid (α-LA) precursors from membrane lipids is considered the rate limiting step for *de novo* JA biosynthesis. This step is catalysed by the plastid-localized phospholipases A1 (PLA1s), including DEFECTIVE IN ANTHER DEHISCENCE1 (DAD1) in Arabidopsis (Ishiguro *et al*., 2001; Hyun *et al*., 2008; Ellinger *et al*., 2010; Kelly & Feussner, 2016; Wang *et al*., 2018; Morin *et al*., 2023). Genetic approaches to block jasmonate production in leaves have been hampered by the high degree of functional redundancy among *PLA1* genes (Ellinger *et al*., 2010). Although DAD1 is primarily known for its role in floral fertility (Ishiguro *et al*., 2001) and its single mutation is insufficient to reduce foliar jasmonate levels, its contribution to jasmonate production cannot be discounted based on its strong transcriptional induction (Hyun *et al*., 2008; Ellinger *et al*., 2010; Rudus *et al*., 2014; Kimberlin *et al*., 2022) and its established catalytic activity (Ishiguro *et al*., 2001; Hyun *et al*., 2008; Seo *et al*., 2009). In support of this, ectopic expression of *DAD1* in leaves led to a substantial increase leaf jasmonate levels (Rudus *et al*., 2014; Kimberlin *et al*., 2022).

Here, we report the identification of inosine 5’-triphosphate (ITP) as a small molecule inhibitor of the wound response in Arabidopsis. Named wound-induced jasmonate inhibitor 1 (wjin1), wjin1 had a global impact on the wound-regulated transcriptome and associated physiological responses, including resistance against insect herbivory. Consistently, jasmonate levels were significantly reduced in wounded leaves cotreated with wjin1. Exogenous α-LA conversion to jasmonate was not hindered, indicating inhibition at or upstream of the lipolysis step. *In vitro* lipase assays using purified DAD1 demonstrated inhibition of its activity by sub micromolar concentrations of wjin1. Molecular docking and site-directed mutagenesis were used to predict key residues involved in the wjin1-DAD1 interaction.

## Materials and Methods

### Plant and chemical materials

*Arabidopsis thaliana* ecotype Columbia-0 (Col-0) was used as the wildtype (WT). Transgenic lines composed of the *CYP94B3* promoter fused to β-glucuronidase (GUS) (*CYP94B3pro:GUS*) and *DAD1* fused to a *Myc* epitope tag driven by a dexamethasone (dex)-inducible promoter (*Pdex:DAD1-Myc*) have been previously described (Koo *et al*., 2014; Kimberlin *et al*., 2022). Plants were grown in climate-controlled growth chambers under a 16 h light/8 h dark photoperiod at 22°C and 100–120 μE m^−2^ s^−1^. Seeds were surface sterilized with 40% bleach and sown either on soil or on Linsmaier and Skoog (LS) media (Caisson Laboratories, UT, USA) supplemented with 0.7% (w/v) Phytoblend agar, 0.7% (w/v) sucrose, and appropriate antibiotics. Arabidopsis plants used for insect feeding assays were grown under a short-day photoperiod (10 h light / 14 h dark) at 22 °C and 100–120 μE m^−2^ s^−1^.

Inosine 5’-triphosphate (ITP), inosine (hypoxanthine 9-β-D-ribofuranoside), inosine 5’-monophosphate (IMP), inosine 5’-diphosphate (IDP), (±)-jasmonic acid (JA), methyl jasmonic acid (MeJA), α-linolenic acid ((9Z,12Z,15Z)-octadeca-9,12,15-trienoic acid), pentadecanoic acid (15:0), 3-indoleacetic acid (IAA), gibberellic acid (GA_3_), (±)-abscisic acid (ABA), 1-aminocyclopropanecarboxylic acid (ACC), salicylic acid (SA), dex, 4-methylumbelliferone (4-MU), 4-methylumbelliferyl-β-D-glucuronide (4-MUG), primuline, and phospholipids were purchased from MilliporeSigma (Burlington, MA, USA). Nucleotide 5’-triphosphate (NTP) was purchased from Thermo Fisher Scientific (Waltham, MA, USA), and 2’,3’-dideoxyinosine-5’-triphosphate (ddITP) was a kind gift from Dr. Kamal Singh of the University of Missouri (Columbia, MO, USA). Jasmonoyl-L-Ile (JA-Ile), [^13^C_6_]-JA-Ile, 12-oxophytodienoic acid (OPDA), [^2^H_5_]-OPDA, and dihydro-JA have been described previously (Chung *et al*., 2008; Koo *et al*., 2009). Polyclonal antibody against *Myc* epitope raised in rabbit and horseradish peroxidase-conjugated anti-rabbit secondary antibody were purchased from Abcam (Cambridge, UK) and MilliporeSigma, respectively.

Pharmacological application of chemical compounds was done either by submerging the whole plant in liquid media containing each compound or by foliar spraying of the compound solutions. For submergence treatments, 14-d-old plants grown on LS media were flooded with a solution containing each compound and incubated typically for 2 h or as indicated in figures. Co-treatment of hormones was carried out by pre-incubating the seedlings with ITP (100 μM) 30 min prior to adding solutions containing MeJA (100 μM for 2.5 h) (Zander *et al*., 2020), SA (300 μM for 3 h) (van Leeuwen *et al*., 2007), GA_3_ (100 μM for 2 h) (Lantzouni *et al*., 2017), IAA (10 μM for 2 h) (Paponov *et al*., 2008), ABA (100 μM for 2 h) (Fujii *et al*., 2009), ACC (1 mM for 4 h) (Krcková *et al*., 2018) or mock (LS medium). For salt and polyethylene glycol (PEG) treatments, 300 mM NaCl and 20% PEG-8000 were used for 4 h (Xiong *et al*., 1999; Gonzalez *et al*., 2024). For flower assays, developing inflorescence on stems with approximately 15 siliques was dipped in the mock (0.001% (v/v) Tween-20 in water) or ITP (100 µM, 0.001% (v/v) Tween-20) solution for 1 min. Photo was taken and silique lengths were determined ten days after the treatments when a total of about 30 siliques developed per stem. Pollen viability assay was carried out 12 h after dipping of the inflorescences as described previously (Schilmiller *et al*., 2007; Koo *et al*., 2011).

The α-LA feeding assays followed established protocols as outlined in (Koo *et al*., 2005; Kimberlin *et al*., 2025). Seedlings (14-16 d-old) grown on LS plates were preincubated in water for 1 h while being gently agitated on an orbital shaker under light (80–100 µE m^−2^ s^−1^) at room temperature (25 °C). ITP was added to the solution at a final concentration of 100 μM (0.001% Tween-20) and incubated for 30 min before adding 100 μM α-LA. Seedlings were removed from the solution at indicated times, briefly blotting on Kimwipes, weighed, flash-frozen in liquid N_2_ and stored at -80 °C.

### Histochemical staining and quantitative β-glucuronidase assay

Histochemical GUS staining was performed as previously described (Schilmiller *et al*., 2007; Koo *et al*., 2014). Image was taken using a stereomicroscope (SZ-PT Olympus, Tokyo, Japan).

Quantitative *β*-Glucuronidase (GUS) activity was determined as described (Blázquez, 2007). Frozen seedlings (30–50 mg) without roots were homogenized in 250 μL of extraction buffer (50 mM sodium phosphate, 10 mM EDTA, 0.1% (v/v) Triton X-100, 0.1% (w/v) SDS, 0.1 mM PMSF, 10 mM β-mercaptoethanol, pH 7.0). The reaction mixture, consisting of 670 μL of 1 mM 4-methylumbelliferyl *β*-D-glucuronide (4-MUG, MilliporeSigma) and 200 μL plant extracts, was incubated at 37°C for 30 min. The reaction was stopped by adding the mixture to a nine-fold volume of pre-warmed (37°C) 1 M sodium carbonate. Fluorescence intensity was recorded using BioTek Synergy H1 Hybrid (Agilent, Santa Clara, CA) microplate reader at 355 nm excitation and 460 nm emission wavelengths. GUS activity was normalized to the mock controls.

### Pollen viability and chlorophyll measurements

Pollen viability assay was according to the previously described procedure (McConn & Browse, 1996; Schilmiller *et al*., 2007). Pollens collected from WT flowers 12 h after dipping inflorescence for 30 s with aqueous 0.001% Tween-20 solution with or without (mock) wjin1 was stained with equal concentrations (1 μg/mL in 17% sucrose (w/v)) of fluorescein diacetate and propidium iodide and imaged under a Leica TCP SP8 STED confocal microscope using a 40x oil-immersion objective lens. Fluorescein diacetate and propidium iodide signals were detected at 510-560 nm and 620-680 nm, respectively. Percentage was determined from ten independent trials of 10-20 pollens each.

Chlorophyll was extracted from plant tissues with 80% (v/v) acetone. Total chlorophyll content was determined spectrophotometrically using the equation developed by Lichtenthaler (Lichtenthaler, 1987): *C_a+b_* = 7.15A_663.2_ + 18.71A_646.8_. Chlorophyll levels were normalized by the mock control, which was set to 100.

### Insect feeding assays

The no-choice insect assay was using *Spodoptera exigua* (beet armyworm) (Benzon, Research, PA, USA), according to previously described methods (Poudel *et al*., 2016). Twenty eight-day old plants were sprayed with solutions containing either a mock (0.001% Tween-20) or 100 μM wjin1 (0.001% Tween-20) 1 h prior to the application of insect larvae, and once every six days during the trial. Feeding arenas were set up by caging four freshly hatched neonates with two plants per cage. Ten feeding arenas per genotype were set up, and insects were allowed to feed for 18 d in a growth chamber maintained at 22 °C with a short-day photoperiod (10 h light/14 h dark). At the end of the feeding trial, the body mass of individual insects and the fresh weight of the residual plant mass were determined.

Insects were also raised on an artificial insect diet (Southland Product, Arkansas, USA) supplemented with either water as control or 100 μM wjin1. Approximately 100 *S. exigua* eggs were hatched and grown on the diet for seven days. The weights of ten random larvae were measured daily.

### Wounding assays

Mechanical wounding of Arabidopsis was performed by crushing leaves (typically leaf 3 and 4) perpendicular to the midvein using a pair of hemostats with serrated tips for the durations indicated in each figure (Herde *et al*., 2013). Leaves of younger (<15-d-old) and older (>25-d-old) plants were wounded once or twice per leaf, respectively. For wjin1 and wounding cotreatment, 15-d-old plants were submerged in solution containing wjin1 (100 μM, 0.001% Tween-20) while 25-d-old plants were foliar sprayed with the solution 30 min before wounding.

Wound-induced growth inhibition (WIGI) assays were performed according to the methods described by Poudel at al. (Poudel *et al*., 2016). Solutions containing either mock (0.001% Tween-20) or 100 μM wjin1 (0.001% Tween-20) were sprayed on scheduled days, 30 min prior to wounding. Trichomes on the systemic leaf 8 were imaged using an Axio Imager A2 microscope (Carl Zeiss, Jena, Germany). The number of trichomes was counted within a 25 mm^2^ area and the results from six plants were averaged for each treatment.

### Jasmonate quantification

Jasmonates were extracted from 30-50 mg of frozen tissues following a previously described method (Koo *et al*., 2014). Quantification of OPDA, JA, and JA-Ile was done using an electrospray ionization triple quadrupole tandem mass spectrometer (Xevo TQ Absolute XR, Waters, Milford, MA, USA) operating in negative ion mode, coupled with ultraperformance liquid chromatography (ACUITY UPLC H-class, Waters), as detailed previously (Koo *et al*., 2014). Samples (5 µL) were separated on an Ascentis Express C18 column (2.7 mm, 2.1 × 50 mm; Millipore Sigma, MO, USA) maintained at 50 °C. A 3-min gradient program was used with methanol (95% aqueous) and 0.1% aqueous formic acid as the mobile phase at a flow rate of 0.4 mL/min. Multiple reaction monitoring detected specific MS/MS transitions of *m/z* 291>165 for OPDA, 296>170 for [^2^H_5_]-OPDA, 209>159 for JA, 211>159 for dihydro-JA, 322>130 for JA-Ile, and 328>136 for [^13^C_6_]-JA-Ile. The LOQ for the analytes in leaf extracts were typically 1 nM for JA and OPDA, and 0.1 nM for JA-Ile. Data acquisition and processing were carried out using MassLynx (v4.1) and TargetLynx software (Waters). Analyte concentrations were calculated by comparison with calibration curves generated from standards.

### Protein analysis

Proteins were extracted from frozen leaves (50–100 mg) as previously described (Kimberlin *et al*., 2021). For electrophoresis, protein extracts were mixed with a sample buffer (2× Laemmli buffer containing 6 M urea) and incubated at 37 °C for 30 min. Twenty mg proteins per lane were resolved on a 10% SDS-PAGE gel and transferred to a PVDF membrane. Membranes were probed with a commercial anti-*Myc* primary antibody (1:3,000 dilution; Abcam, Cambridge, UK) followed by an anti-rabbit HRP-conjugated secondary antibody (1:15,000 dilution; MilliporeSigma). The HRP signal was visualized using SuperSignal West Pico chemiluminescent substrate (Thermo Fisher Scientific, Waltham, MA, USA) and exposed on X-ray film.

Recombinant DAD1 fused to a maltose binding protein (MBP) at the N-terminus was expressed and purified from *Escherichia coli*. The gene construct (*MBP-DAD1*) was generated by PCR-amplifying the full length *DAD1* open reading frame excluding the predicted plastid transit peptide sequence (1-270 bp) from cDNA prepared from Arabidopsis leaf tissue. PCR was performed using Phusion High Fidelity Polymerase (New England Biolabs, Ipswich, MA, USA) with the primers DAD1ΔTP_BamHI F and DAD1_SalI R (Table S1). The resulting PCR fragment was initially cloned into the pGEM-T Easy system (Promega, Madison, WI, USA) for sequence verification. The site-directed mutagenesis was performed on the resulting MBP-DAD1 pGEM-T Easy construct using the Q5 Site-Directed Mutagenesis Kit (New England BioLabs, Ipswich, MA) following the manufacturer’s protocol using mutagenic primers (Table S1). The resulting constructs, with substitutions in the predicted ITP-binding motifs R141A, H294A, and K421A were then subcloned into the pMAL-c2X plasmid vector (Addgene, Watertown MA, USA) using the *BamH*I and *Sal*I restriction sites and transformed into *E. coli* BL21 (DE3) strain.

For recombinant protein purification, precultures of the BL21 (DE3) carrying *MBP-DAD1* or the *DAD1* variants were inoculated into a tenfold volume of Luria-Bertani (LB) medium (containing 0.2% glucose) and grown to an OD_600_ 0.8 at 37°C. After adding 0.2 mM IPTG the culture was transferred to 14 °C and incubated for 1.5 h. Cells were spun down and resuspended in 50 mM potassium phosphate buffer (pH 6.0) (8 mL per 250 mL culture) and were sonicated (Qsonica, CT, USA) for 15 min (10-s pulses at 10-s intervals at 35% amplitude) on ice. After centrifugation at 10,000 × g for 45 min at 4°C, the supernatant was mixed with 400 μL amylose resin (New England Biolab, MA, USA) and incubated overnight at 4°C. The resulting protein-resin mixture was washed with 50 mM potassium phosphate buffer (pH 6.0), and the proteins were eluted with elution buffer (10 mM maltose in 50 mM potassium phosphate buffer, pH 6.0).

### RNA analysis

Total RNA was isolated from 50-100 mg of finely ground frozen tissues using a ten-fold volume of TRIzol reagent (Thermo Fischer Scientific, Waltham, MA, USA), followed by purification using the Direct-zol RNA MiniPrep Plus Kit (Zymo Research, Irvine, CA, USA) according to the manufacturers’ instructions. Subsequently, 1 μg of RNA was reverse transcribed using the iScript Reverse Transcription Supermix (Bio-Rad, Hercules, CA, USA). Quantitative PCR (qPCR) was carried out using the iTaq SYBR Green Supermix (Bio-Rad) and a CFX96 Touch real-time PCR detection system (Bio-Rad) using the primers listed in Table S1. *ACTIN8* (*ACT8*, At1g49240) was used as an internal reference gene, and the transcript abundance was expressed relative to the mock treatment.

For RNA sequencing (RNA-seq) analysis, 14-d-old Arabidopsis seedlings were incubated in solutions containing a mock (0.001% (v/v) Tween-20 in water) or 100 μM wjin1 (0.001% (v/v) Tween-20) for 30 min prior to wounding. Leaves number 3 and 4 were crushed perpendicular to the midvein using serrated-tip hemostats. Seedling was flash frozen in liquid N_2_ after 2 h. Total RNA was isolated using the RNeasy Plant Mini Kit (Qiagen) and treated with the TURBO DNA-free kit (Thermo Fisher Scientific, MA, USA) according to the manufacturer’s instructions. RNA integrity was evaluated using the RNA Nano 6000 Assay Kit on a Bioanalyzer 2100 system (Agilent Technologies, CA, USA). RNA-seq was done by Novogene (Sacramento, CA, USA) using the Illumina NovaSeq 6000 PE150 platform. Standard Novogene data analysis pipeline was used for bioinformatics analysis (Kimberlin *et al*., 2021; Kataya *et al*., 2025).

### *In vitro* lipase assay and lipid analysis

The lipase assay reaction mixture (50 μL) contained 50 mM potassium phosphate buffer (pH 6.0), 4 mg phospholipids (MillaporeSigma), 0.2% Triton X-100, purified protein (10 μg), and varying concentrations of wjin1 or other compounds. After incubation for 25 min at 25°C, the reaction was stopped by adding hot isopropanol (> 90°C), and total lipids were extracted with hexane-isopropanol as described (Hara & Radin, 1978; Koo *et al*., 2005). A known amount of 15:0 was included as an internal reference for subsequent GC quantification (15:0 was omitted in samples used for TLC imaging). The final solvent extract was dried under a N_2_ stream and reconstituted in 100 μL of chloroform.

Fatty acid methyl esters (FAMEs) were quantified using gas chromatography with a flame ionization detector (GC-FID) as previously described (Koley *et al*., 2022; Morley *et al*., 2023; Kimberlin *et al*., 2025). Free fatty acids were separated from polar lipids on Silica Gel 60 plates (MilliporeSigma) developed in a neutral lipid solvent system (hexane/diethyl ether/acetic acid = 80/20/1 (v/v/v)). Lipids were stained with primuline (0.05% in 80% aqueous acetone) and visualized under UV light (White *et al*., 1998). Free fatty acids were recovered from the TLC plates and derivatized to FAMEs using a methanolic boron trifluoride solution (MilliporeSigma). FAMEs dissolved in hexane were separated on a DB-23 capillary column (Agilent Technologies, Santa Clara, CA, USA) using a Focus GC-FID (Thermo Scientific). Data were analyzed using XCalibur software.

### Pathogenicity assays

*Arabidopsis* plants were grown in a growth chamber with a photoperiod of 8 h light / 16 h dark at 22 °C and 75% humidity. For infiltration-based inoculation, the leaves of 4-week-old plants were infiltrated with a bacterial suspension of either 1 × 10^6^ CFU mL^−1^ (half-leaves for visual disease assays) or 5 × 10^4^ CFU mL^−1^ (whole leaves for *in planta* bacterial growth assays) in 10 mM MgCl_2_ using a needleless syringe. Excess bacterial suspension was removed from leaf surfaces using absorbent tissue. Plants were returned to the growth chamber for the duration of the experiment. For both disease and bacterial growth assays, DC3000 and the DC3000 *cor*^-^ *cma*^-^ *cfa*^-^ triple mutant (abbreviated hence forth *cor*^-^) were each infiltrated into at least 24 leaves in 12 plants treated with or without 100 µM wjin1 per experiment. Disease assays were monitored for three days post inoculation (dpi), when photos were taken. For bacterial growth measurement, four leaf disks (equivalent to a total leaf area of 0.5 cm^2^) were collected from four different inoculated plants (one disk per plant) at 0 and 3 dpi. Leaf disks were ground in 10 mM MgCl_2_, and a dilution series was made prior to plating on *Pseudomonas* agar. Bacterial colonies were counted after two days incubation at 28 °C.

### Computational modeling

The top-ranked 3D model generated by AlphaFold 3 (Abramson *et al*., 2024) with default settings was used for molecular docking with AutoDock Vina (Trott & Olson, 2010) to predict the DAD1-ITP interaction. The docking box was centered at the DAD1 active site (Ser295, Asp352, and His418) (Ishiguro et al., 2001; Kimberlin et al., 2022) with dimensions of 34 Å × 34 Å × 34 Å. The exhaustiveness parameter was increased from the default value of 8 to 32 to enhance conformational sampling of binding modes. The initial ITP conformation was generated from its SMILES string using Omega 6.1.1.3 (OpenEye, Cadence Molecular Sciences) (Hawkins *et al*., 2010; Hawkins & Nicholls, 2012) and then docked onto DAD1 using AutoDock Vina. During docking, ITP was treated as fully flexible, while the side chains of residues Cys220, Glu419, and Lys421 near the active site were treated as flexible. The lowest-energy conformation was selected as the predicted DAD1-ITP binding mode. Figures were generated using UCSF Chimera (Pettersen *et al*., 2004).

## Results

### Wjin1 inhibits expression of wound-responsive genes

A chemical screen was carried out to identify small molecules capable of altering the expression of a wound- and/or jasmonate-responsive reporter system. The Arabidopsis reporter plant, *CYP94B3pro-GUS* expresses a GUS gene controlled by the *CYP94B3* gene promoter (Koo *et al*., 2014). The *CYP94B3* encodes a hydroxylase involved in jasmonate turnover and its transcripts are induced within 15 minutes of wounding or jasmonate in a COI1-dependent manner (Koo *et al*., 2011; Attaran *et al*., 2014). Fourteen-day old *CYP94B3pro-GUS* plants were pre-treated with various compounds before wounding their leaves (leaf 4). Two hours after wounding, the plants were subjected to histochemical staining for GUS activity. From this screen, one compound was identified to greatly weaken GUS signal (Fig. 1a). Except for the areas immediately adjacent to the crushed cells, staining throughout the rest of the aerial tissues was nearly abolished (Fig. 1a). However, treatment with the compound in the absence of wounding did not cause any changes to GUS signal compared to the mock control. Roots were constitutively stained consistent with the previous report (Koo *et al*., 2014). Staining in roots indicated that the compound does not interfere with the general expression of *CYP94B3pro-GUS* or the histochemical staining process. We named this compound ‘wjin1’ for ‘wound-induced jasmonate inhibitor 1’.

**Figure 1.**
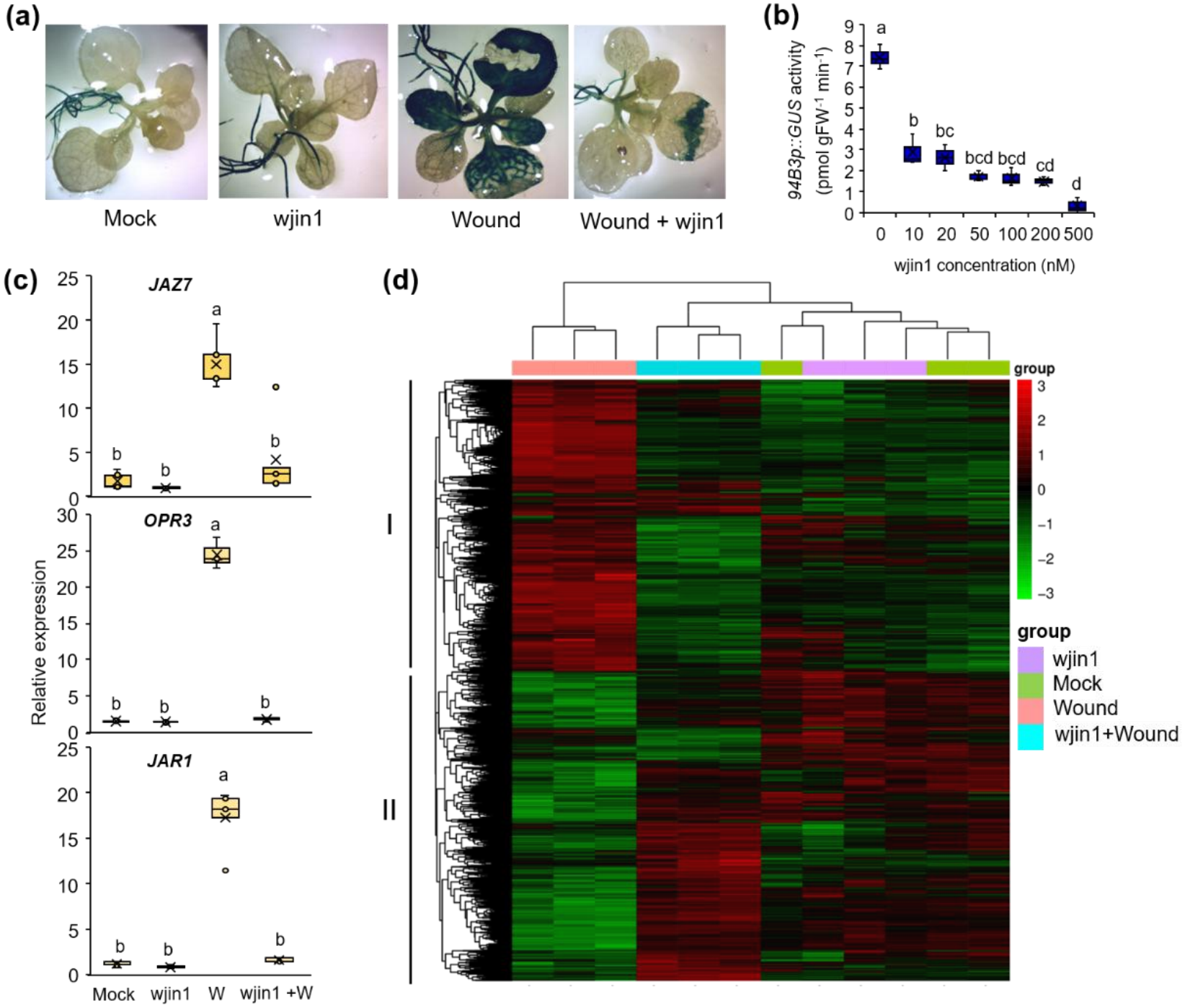
Wjin1 inhibits wound-inducible gene expression. (a) Histochemical staining of 14-d-old *94B3pro:GUS* plants. Plants were submerged in mock solution (0.001% (v/v) Tween-20 in water) or 100 μM wjin1 (0.001% (v/v) Tween-20) 30 min prior to wounding. Leaf 4 was crushed using serrated hemostats. Histochemical GUS staining was processed 2 h post wounding. (b) Quantification of GUS activity in wounded *94B3pro:GUS* seedlings across a range of wjin1 concentrations. Graphs are based on three biological replicates. (c) Relative expression of wound-responsive marker genes *JAZ7*, *OPR3*, and *JAR1* in wildtype (WT) seedlings as determined by RT-qPCR. Treatments were identical to (a) except that wounding (W) was for 1 h. *ACT8* was used as the internal reference. Box plots represent the interquartile range (middle 50%), with whiskers denoting maximum and minimum values (n = 4 biological replicates). Letters in graphs denote significant differences (*t*-test, p < 0.05). (d) Heat map and hierarchical clustering of DEGs (p < 0.05, n=3) from RNA-seq analysis of wounded (2 h) or unwounded Arabidopsis seedlings pretreated with mock or 100 μM wjin1 (30 min). Red and green indicate high and low expression, respectively, normalized within each row.

A quantitative GUS activity assay was performed to determine the dose-dependent responses to wjin1 (Fig. 1b). Fourteen-day-old *CYP94B3pro-GUS* plants were pretreated with wjin1 concentrations ranging from 0 to 500 nM. Two hours post-wounding, GUS activity was quantified using a fluorescence assay (Blázquez, 2007). Notably, treatment with 0.5 μM wjin1 led to a significant reduction in GUS activity, close to the baseline (Fig. 1b). The activity at 10 nM was approximately 39% of the maximal activity set at 0 nM wjin1, indicating that the half-maximal inhibitory concentration (IC_50_) falls within this range (Fig. 1b). Despite this high potency, a concentration of 100 μM was chosen for ensuing bioassays (unless otherwise noted) to ensure a complete response.

To test if the inhibitory effect of wjin1 extends beyond *CYP94B3pro-GUS* expression, the expression of three wound- and/or jasmonate-responsive marker genes, *JAZ7, OPR3,* and *JAR1* was examined. RT-qPCR analysis showed that wound induction of all three transcripts was significantly inhibited by wjin1 (Fig. 1c). However, wjin1 treatment of unwounded controls did not alter expression over the mock control.

The investigation was then expanded to the transcriptome level. RNA samples from 14-d-old plants treated with ‘mock’, ‘wjin1’, ‘wounding’, or ‘wjin1+wounding’ were subjected to an RNA-seq analysis. Principal component analysis using the normalized read values (FPKM) showed that all six replicates of ‘mock’ and ‘wjin1’ clustered together with no clear separation. In contrast, the three replicates for the ‘wound’ or ‘wjin1+wound’ clustered separately from each other and from the ‘mock’ and ‘wjin1’ groups (Fig. S1a). This indicates that while wjin1 alone did not cause significant transcriptional changes over the mock control, it strongly altered the wound-responsive transcriptome.

A total of 2,123 genes were differentially expressed in response to wounding compared to the mock control (|log_2_fold changed (FC)| ≥ 1, *p* < 0.05; Fig S1b, Table S2). Among these, 78% (1,646) were up-regulated. However, when plants were co-treated with wjin1 and wounding, only 427 genes were up-regulated over mock, representing a 74% reduction in number of genes induced by wounding. Wjin1 also attenuated downregulation of genes. While 474 genes were downregulated by wounding (compared to ‘mock’), 51 genes were downregulated in plants cotreated with wjin1 and wounding, an approximately 90% reduction in the number of genes repressed by wounding (Fig S1b, Table S2). These inhibitory effects of wjin1 on wound-regulated genes are clearly visible in the hierarchical clustering heatmap (Fig. 1d, Table S3). On the horizonal dimension, the six replicates of ‘mock’ and ‘wjin1’ groups clustered together on the right side of the heatmap, whereas the three replicates of the ‘Wound’ samples were clustered independently on the far left. The ‘wjin1+Wound’ samples were positioned in between, clustering more closely with the ‘mock’ and ‘wjin1’ groups due to the dampened response. The vertical axis was divided into two large groups (I and II). Genes in group I were up-regulated in ‘Wound’ samples (red) but were attenuated in ‘wjin1+Wound’ (green). The reverse was true for group II, where genes were downregulated by wounding (green) compared to the ‘mock’ (red), but this downregulation was diminished by wjin1 in the ‘wjin1+Wound’ samples (red). Despite strong suppression of wound-regulated genes, there were 478 genes differentially expressed in the ‘wounding + wjin1’ treatment compared to ‘mock’ indicate that wjin1 does not completely block all wound-regulated gene expression (Fig. S1b). Gene Ontology (GO) analysis showed that the genes in group I whose wound-induction was inhibited by wjin1 are typically associated with ‘vesicle-mediated transport’, ‘response to wounding’, ‘response to jasmonic acid’, and ‘regulation of defense response’ (Fig. S1c). Genes in group II were predominantly related to photosynthesis, chloroplast function, and cell division.

Together, these results establish that a wide array of wound-responsive gene expression is suppressed by wjin1, while wjin1 itself has minimal effects on basal gene expression.

### Wjin1 is not an indiscriminate inhibitor of plant processes

The strong transcriptional influence of wjin1 across many wound-regulated genes prompted us to test its effects on a broad range of physiological processes. First, Arabidopsis growth under standard conditions was monitored over five weeks in the presence or absence of wjin1. Beginning one-week post-germination, the aerial parts of soil grown plants were sprayed with wjin1 once weekly for five weeks. No noticeable differences in their overall morphology or above-ground tissue mass were observed between the mock and wjin1 treatment groups during this period (Fig. 2a and b).

**Figure 2.**
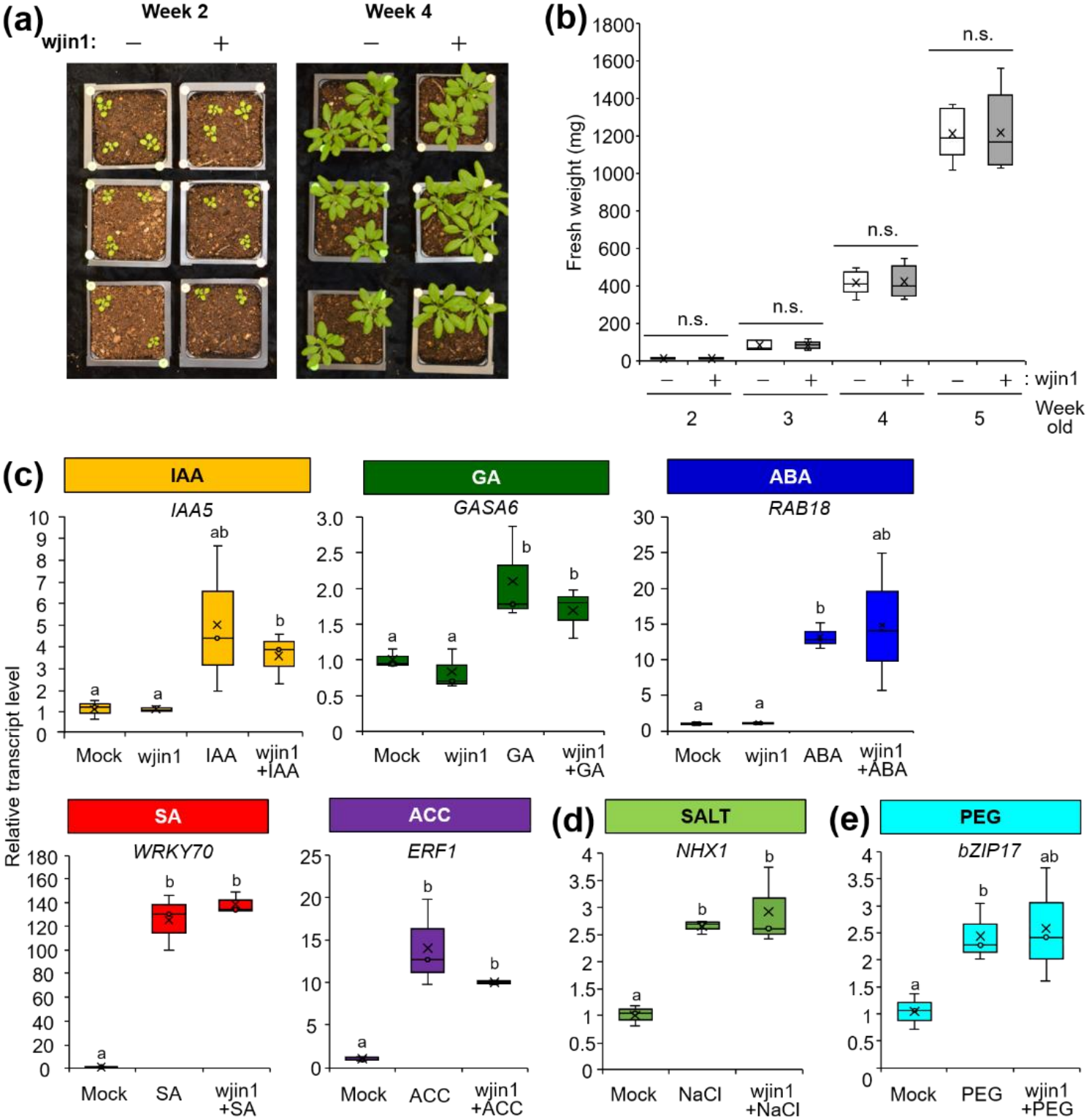
Effects of wjin1 on plant growth and responses to hormones and stresses. (a-b) Representative photo (a) and fresh weight measurements (b) of the aerial tissues of WT plants grown with or without wjin1. Plants were foliar-sprayed every seven days for five weeks with solutions containing mock (0.001% (v/v) Tween-20) or wjin1 (100 μM, 0.001% Tween-20 (v/v)). Data represent the middle 50% quartile with whiskers denoting maximum and minimum values of five biological replicates. No significant (n.s.) differences (*t*-test, p > 0.05) between treatments are denoted. (c-e) RT-qPCR analysis of marker genes for auxin, gibberellin, abscisic acid, salicylic acid, ethylene (ACC), salt stress (d), and osmotic (PEG) stress (e). Fourteen-day-old Arabidopsis seedlings were pre-incubated for 30 min in mock solution (0.001% (v/v) Tween-20) or 100 μM wjin1 (0.001% Tween-20 (v/v)) by submersion, followed by a 3 h treatment with IAA (10 μM), GA_3_ (100 μM), ABA (100 μM), SA (300 μM) or ACC (1 mM). Expression levels were normalized to *ACT8* as the reference gene and are shown relative to the mock control set to 1. Data represent three biological replicates with letters indicating significant differences (p < 0.05; *t*-test).

Next, the expression of marker genes in response to five major plant hormones was examined using RT-qPCR analysis (Fig. 2c). Relative transcript levels of *IAA5* (Weijers & Wagner, 2016), *GASA6* (Qu *et al*., 2016), *RAB18* (Jeannette *et al*., 1999), *WRKY70* (Li *et al*., 2004), and *ERF1* (Solano *et al*., 1998) increased after incubating Arabidopsis plants (14-d-old) with exogenous auxin (IAA), gibberellin (GA), abscisic acid (ABA), salicylic acid (SA), and 1-aminocyclopropane-1-carboxylic acid (ACC, an ethylene precursor), respectively. These marker genes were induced to similar levels in plants pre-incubated with wjin1, indicating no inhibition of the transcriptional response to these hormones (Fig. 2c). In addition, transcriptional responses of *NHX1*(Yokoi *et al*., 2002) and *bZIP17* (Cifuentes-Esquivel *et al*., 2018) to salt (NaCl) and osmotic stress (polyethylene glycol (PEG)), respectively, occurred normally regardless of the wjin1 treatment (Figs. 2d and 2e).

Two other physiological responses unrelated to wounding were examined. First, root growth was tested in the presence or absence of wjin1 and/or ACC. The roots of 8-d-old seedlings grown vertically on solid plate media containing wjin1 reached lengths similar to those of the mock control (Fig. S2a). The addition of exogenous ACC to the media significantly repressed root elongation (Růzicka *et al*., 2007), but the inclusion of wjin1 had no significant influence on the ACC inhibition of root growth (Fig. S2a).

Secondly, the impact of wjin1 on plant defense against bacterial pathogens was examined. Leaves of 20-day-old plants were infected with either *Pseudomonas syringae* pv. *tomato* (Pst) DC3000 or the coronatine-deficient strain, Pst DC3000 *cor^−^*, in the presence or absence of wjin1. Plants were foliar sprayed with either a mock buffer or with wjin1 immediately prior to bacterial infiltration. Plants inoculated with DC3000 displayed clear symptoms such as leaf yellowing within three days of infection, which was reflected by an approximately 100,000-fold increase in bacterial titer over 3 days (Fig. S2b). Plants infected with the *cor^−^* strain did not exhibit symptoms as severe as those infected with DC3000 and showed an expected, significant reduction in bacterial titers of 10 to 100-fold (Fig. S2b). However, the presence of wjin1 did not significantly alter bacterial growth for either strain.

Together, these results indicate that wjin1 does not indiscriminately interfere with normal plant growth or response to various stressors.

### Wjin1 attenuates plant responses to wounding and insect herbivory

Having established that wjin1 is not a broad-spectrum, non-specific inhibitor of plant processes, we returned to its effects on wound-related phenotypes. First, wjin1 was tested for its ability to counter the growth inhibition typically induced by repetitive wounding (Zhang & Turner, 2008). Wounding was administered according to a wound-induced growth inhibition (WIGI) assay regimen (Poudel *et al*., 2016) using 18-d-old plants over a 14-d period. During this time, plants were sprayed with mock or wjin1 solutions once weekly. Plant growth was inhibited by WIGI in both mock and wjin1 groups (Fig. 3a and b). However, those treated with wjin1 were visibly larger and acquired greater fresh mass than those wounded without wjin1. Using the same set of WIGI-treated plants, trichome formation was assessed as an additional indicator of wound response (Fig. 3c and d) (Yoshida *et al*., 2009; Poudel *et al*., 2019). Wounding nearly doubled the trichome count in mock-treated plants. However, this increase was significantly dampened in plants co-treated with wjin1.

**Figure 3.**
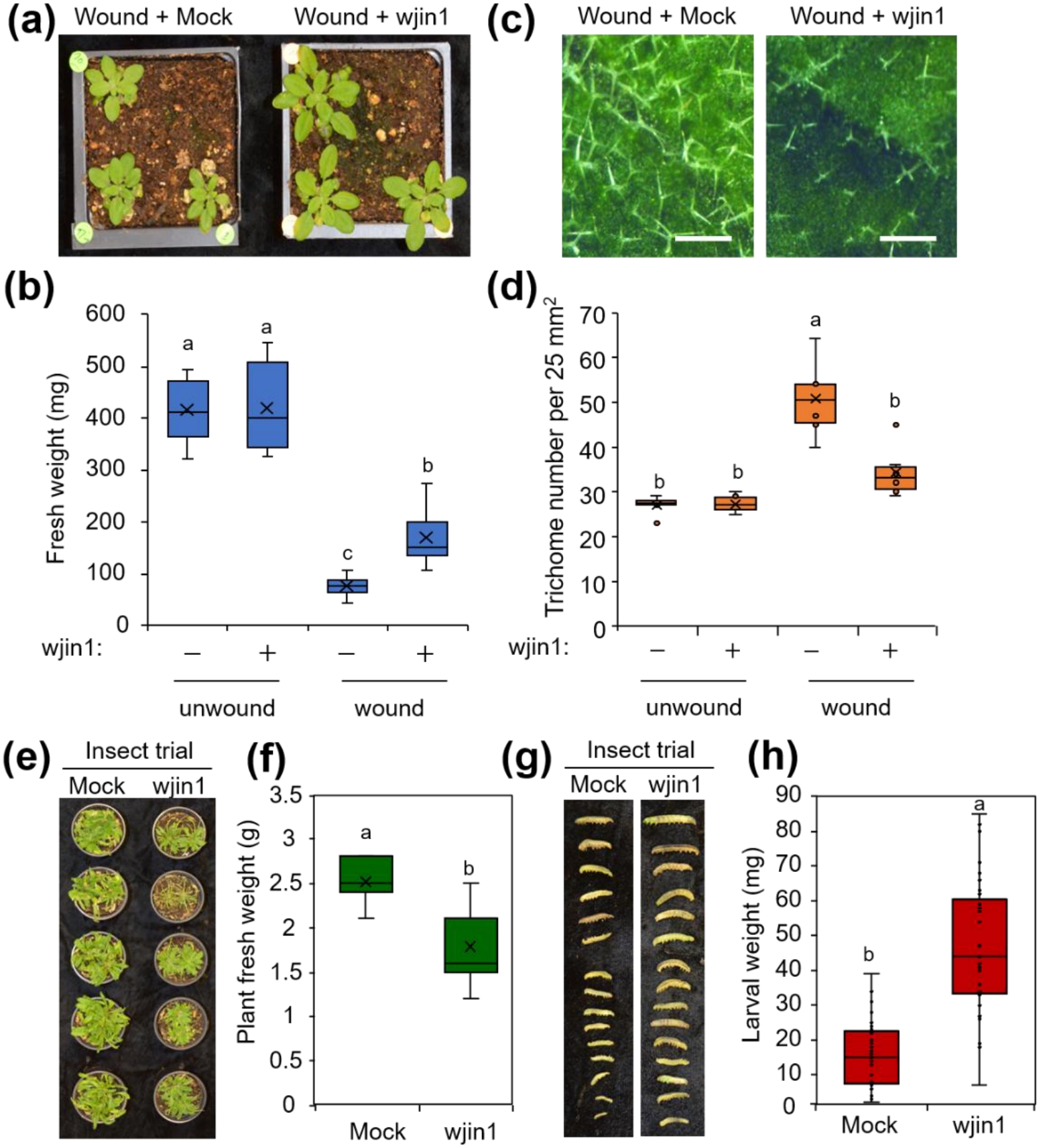
Wjin1 inhibits Arabidopsis responses to mechanical wounding and insect herbivory. (a-b) Representative photographs (a) and tissue weights (b) of arial tissues from wound-induced growth inhibition (WIGI) assay. Mock (water) or wjin1 (100 μM) in 0.001% (v/v) Tween-20 were sprayed 30 min prior to wounding. (c-d) Representative images (c) and counts (d) of trichomes on the leaves of plants treated with WIGI. Trichome density was determined within 25 mm^2^ area on a systemic, undamaged leaf 8. Scale bars = 1 mm. Data are based on 20 (b) or six (d) plant replicates. (e-h) No-choice insect feeding assays. Photographs (e, g) and tissue mass measurements (f, h) of plants (e, f) or *S. exigua* larvae (g, h) following an 18-d feeding trial. Plants were sprayed either with mock (water) or wjin1 (100 μM) in 0.001% (v/v) Tween-20 solutions 1 h prior to setting up feeding arenas and every six days thereafter. Graphs represent measurements from five plants (f) or 30 larvae (g). Letters on graphs denote statistical significance (p < 0.05; *t*-test).

Based on the well-established phenomena of wound triggering defense responses in plants (Mithofer *et al*., 2005; Erb *et al*., 2012), we hypothesized that wjin1 may affect plant resistance to insects. To test, a ‘no-choice’ feeding trial was conducted using the generalist herbivore *Spodoptera exigua* (beet armyworm). Prior to the assay, the direct impact of wjin1 on insect growth was first examined by monitoring *S. exigua* growth on an artificial diet supplemented with wjin1 (Fig. S2c). No significant differences in biomass gain were detected between insects reared on mock versus wjin1-containing diets over the course of 7-day feeding period. Next, a ‘no-choice’ assay was set up by placing freshly hatched *S. exigua* neonates on the rosette leaves of four-week-old plants and allowing them to feed for 18 days (Herde *et al*., 2013) (Fig. 3e-h). Plants were sprayed with either a mock or wjin1-containing solutions one hour prior to setting up the feeding units, and subsequently once every six days. Visual inspection of plants treated with wjin1 sustained greater damage (Fig. 3e), which was further supported by an approximately 30% reduction in the fresh weight of the aerial tissues (Fig. 3f). Consistently, larval size and weight exhibited an inverse correlation with remaining plant biomass, with larvae on the wjin1-treated plants being three-fold heavier than those on the mock-treated (Fig. 3g and 3h).

### Wjin1 does not interfere with jasmonate perception or signaling by plants

Growth inhibition, trichome biogenesis, and insect resistance are classic examples of jasmonate-regulated processes (Howe & Jander, 2008; Zhang & Turner, 2008; Yoshida *et al*., 2009). To test if wjin1 is disrupting these responses by interfering with the jasmonate signaling pathway, plant response to exogenous jasmonate in the presence of wjin1 was examined. Plants grown on media containing wjin1 alone showed no significant differences (p < 0.05) in root lengths or biomass at 7 or 14 days compared to mock controls (Figs. 4a-c). Inclusion of methyl JA (MeJA) in the media strongly inhibited root growth to ca. 25% and 20% of the controls in 7- and 14-d-old plants, respectively, as expected (Staswick *et al*., 1992). However, the inclusion of wjin1 alongside MeJA did not attenuate this inhibitory effect of MeJA on root length (Fig. 4b). Similarly, the severe reduction in plant mass by MeJA was unaffected by wjin1 (Fig. 4c). In addition, wjin1 provided no restorative effect on visibly pale appearance of MeJA-treated plants caused by chlorophyll loss (Figs. 4a and 4d) (Jung, 2004; Johnson *et al*., 2025).

**Figure 4.**
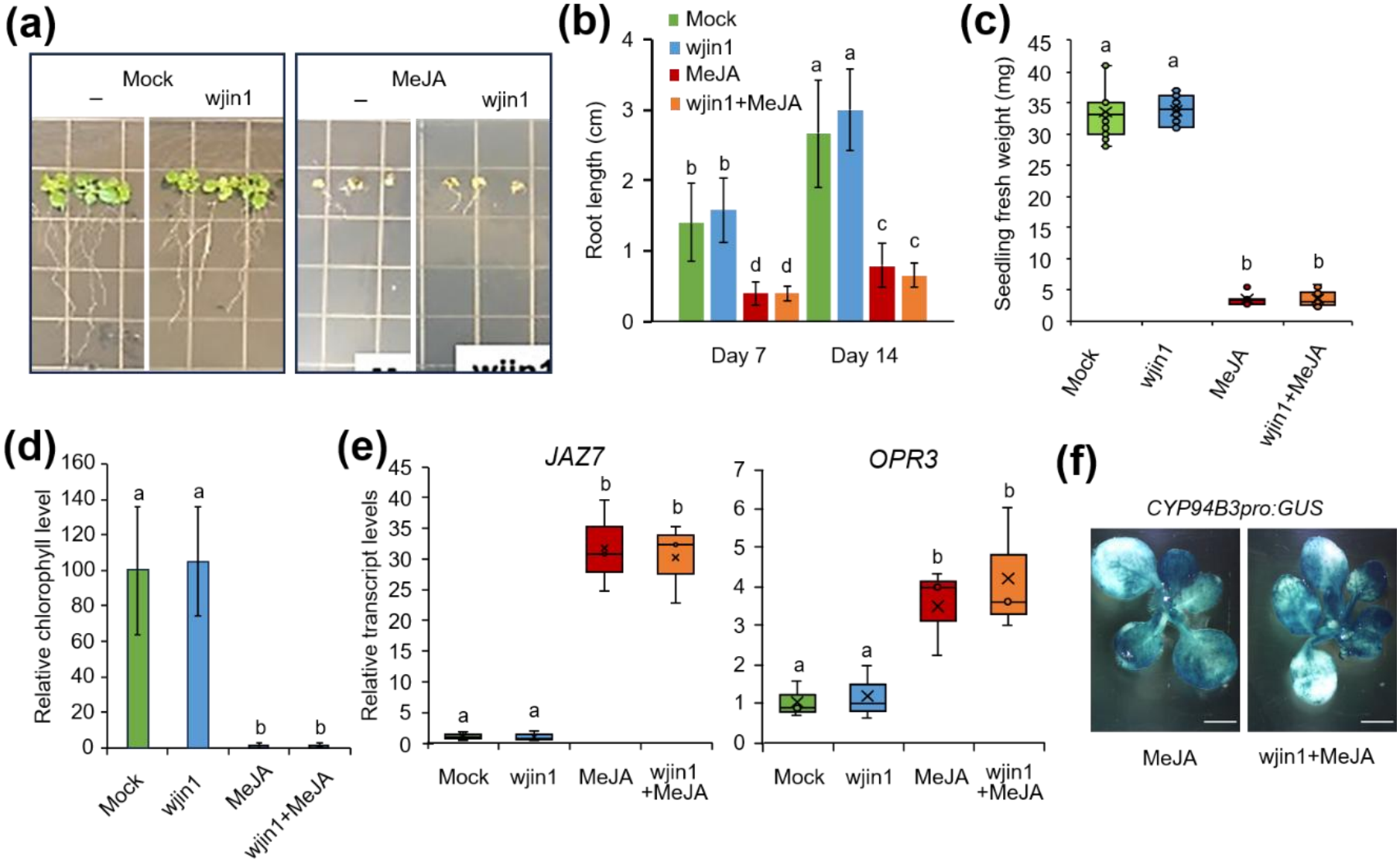
Plant response to exogenous jasmonate in the presence of wjin1. (a-b) Representative image (a) and root length measurements (b) of Arabidopsis grown vertically on media with or without 50 mM MeJA and 100 μM wjin1. Root lengths were determined for 7 and 14-d-old plants (n ≥ 18) (b) while photograph was taken for 25-d-old plants (a). (c-d) Fresh mass (c) (n = 30) and chlorophyll content (d) (n = 8) of plants (25-d-old) grown under same condition as (a-b). (e) RT-qPCR analysis of *JAZ7* and *OPR3* in plants grown in the presence or absence of wjin1 and/or MeJA. Plants (14-d-old) were pre-incubated (30 min) with mock (water) or 100 μM wjin1 in 0.001% (v/v) Tween-20 before incubation with mock or 50 μM MeJA in < 0.01% (v/v) aqueous ethanol for 2 h. Transcript levels are displayed relative to the mock set to 1 (n = 4). (f) Histochemical GUS-staining of 14-d-old *94B3pro:GUS* plants treated as in (e). Letters on graphs denote statistical significance (p < 0.05, *t*-test).

At the transcript level, the jasmonate-responsive marker genes *JAZ7* and *OPR3* were induced by MeJA within 2 h to similar levels with or without wjin1 (Fig. 4e) (Chung *et al*., 2008). Additionally, histochemical staining of *CYP94B3pro:GUS* seedlings displayed no discernible difference between MeJA and MeJA+wjin1 treatments (Fig. 4f).

Collectively, these results indicate that wjin1 interferes with neither the perception nor the downstream signaling of jasmonate, suggesting that its inhibitory effect on the jasmonate-dependent wound responses likely occurs upstream of jasmonate signaling.

### Wjin1 inhibits wound-indued jasmonate biosynthesis without interrupting the exogenous α-LA conversion to jasmonate

One potential way for wjin1 to attenuate the jasmonate-dependent wound response while maintaining a normal signaling response to exogenous jasmonate is by interfering with jasmonate biosynthesis. The current model of jasmonate-dependent wound signaling positions jasmonate biosynthesis upstream of gene expression (Fig. 5a) (Howe *et al*., 2018). To test this, jasmonate contents were determined in wounded (1 h) Arabidopsis plants (14-d-old) preincubated in solutions containing either a mock or wjin1 for 30 min. Wjin1 alone without wounding had no effect on OPDA, JA, or JA-Ile levels compared to the mock control (Fig. 5b). As expected, wounding increased all three jasmonates. However, the accumulation of OPDA and JA was significantly attenuated when plants were pre-treated with wjin1 (Fig. 5b). Average JA-Ile content also showed a clear downward trend, although not statistically significant. The reduction of all three jasmonates suggests that the disruption must occur upstream of OPDA synthesis (Fig. 5a).

**Figure 5.**
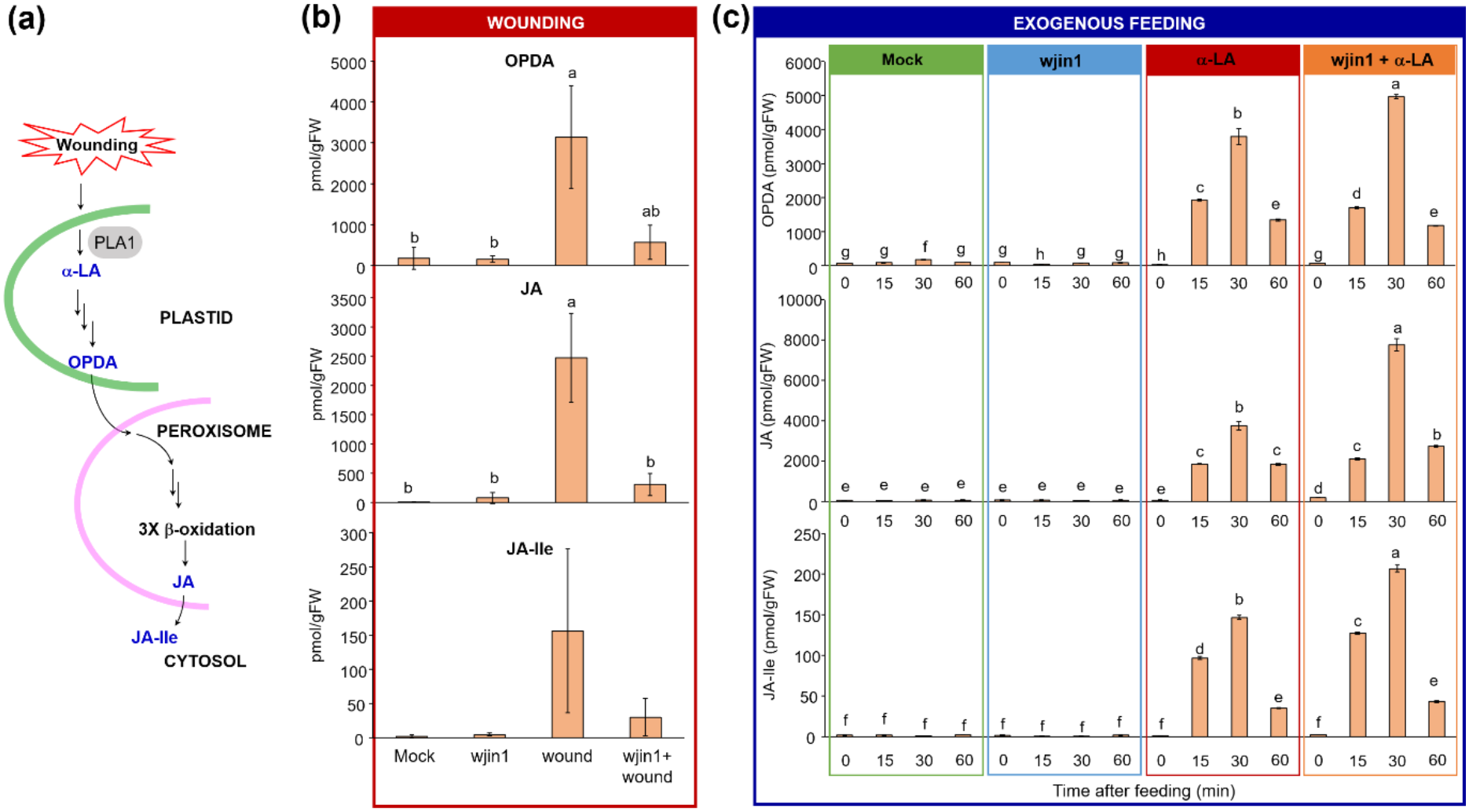
Inhibition of jasmonate biosynthesis by wjin1. (a) Schematic of the jasmonate biosynthetic pathway. Upon wounding, a-LA is hydrolysed from plastid membranes by cpPLA1 and converted to OPDA. OPDA is converted to JA through b-oxidation in the peroxisome. JA is conjugated with isoleucine to form JA-Ile in the cytosol. (b-c) Quantification of OPDA, JA, and JA-Ile in wounded (b) or α-LA fed (c) Arabidopsis plants (14-d-old) in the presence or absence of wjin1. Plants were pre-treated for 30 min in mock (water) or wjin1 (100 μM) in 0.001% (v/v) Tween-20 before wounding for 1 h (b). Exogenous α-LA feeding was via submerging plants in MS media containing 100 μM α-LA (< 0.01% (v/v) DMSO) (c). Data represent means ± SD from four (b) or eight (c) replicates. Letters indicate significant differences (p < 0.05, *t*-test).

OPDA biosynthesis is catalyzed by three sequential enzymatic steps in the plastids that convert α-LA (and 16:3 fatty acids) into OPDA (Wasternack & Hause, 2002). Beyond these enzymatic steps, upstream steps involved in sensing and transducing the wound signal to trigger this pathway remain to be fully elucidated (Toyota *et al*., 2018; Gasperini & Howe, 2024). To narrow down the possible targets of wjin1, the conversion of exogenous α-LA to jasmonates was examined. Application of exogenous α-LA to Arabidopsis seedlings resulted in the accumulation of OPDA, JA, and JA-Ile within 15 min in the absence of wounding, peaking at around 30 min (Fig. 5c) (Kimberlin *et al*., 2022). Importantly, co-treatment with α-LA and wjin1 also resulted in similar levels of OPDA, JA and JA-Ile compared to α-LA without wjin1 (Fig. 5c), indicating that the inhibitory target of wjin1 lies upstream of the α-LA conversion to OPDA.

### Wjin1 suppresses ectopic DAD1-induced jasmonate accumulation in leaves and impairs flower fertility

An upstream step in wound-induced jasmonate biosynthesis that could be a candidate for interference by wjin1 is membrane hydrolysis catalyzed by PLA1s (Ryu, 2004; Kelly & Feussner, 2016). In our previous work (Kimberlin *et al*., 2022), we generated a transgenic Arabidopsis line expressing DAD1 under a dexamethasone (dex)-inducible promotor (*Pdex:DAD1-Myc*). Beyond its primary role in floral jasmonate production, DAD1 transcripts are strongly induced by wounding in leaves (Hyun *et al*., 2008; Rudus *et al*., 2014; Kimberlin *et al*., 2022). Coupled with its established galactolipid lipase activity (Ishiguro *et al*., 2001; Hyun *et al*., 2008), DAD1 is expected to contribute to wound-induced jasmonate biosynthesis in leaves. Indeed, upon ectopic induction by dex, *Pdex:DAD1-Myc* accumulated jasmonates in leaves in the absence of wounding (Kimberlin *et al*., 2022; Holtsclaw *et al*., 2024). We tested whether this inducible JA biosynthesis in *Pdex:DAD1-Myc* plants can be inhibited by wjin1. Foliar application of dex to the leaves of 30-d-old *Pdex:DAD1-Myc* elicited JA accumulation to ∼4,500 pmol/gFW, compared to <50 pmol/gFW in the mock control (Fig. 6a). However, co-treatment of dex and wjin1 resulted in significantly lower JA levels (<1,000 pmol/gFW) compared to dex alone (Fig. 6a), indicating a clear inhibition.

**Figure 6.**
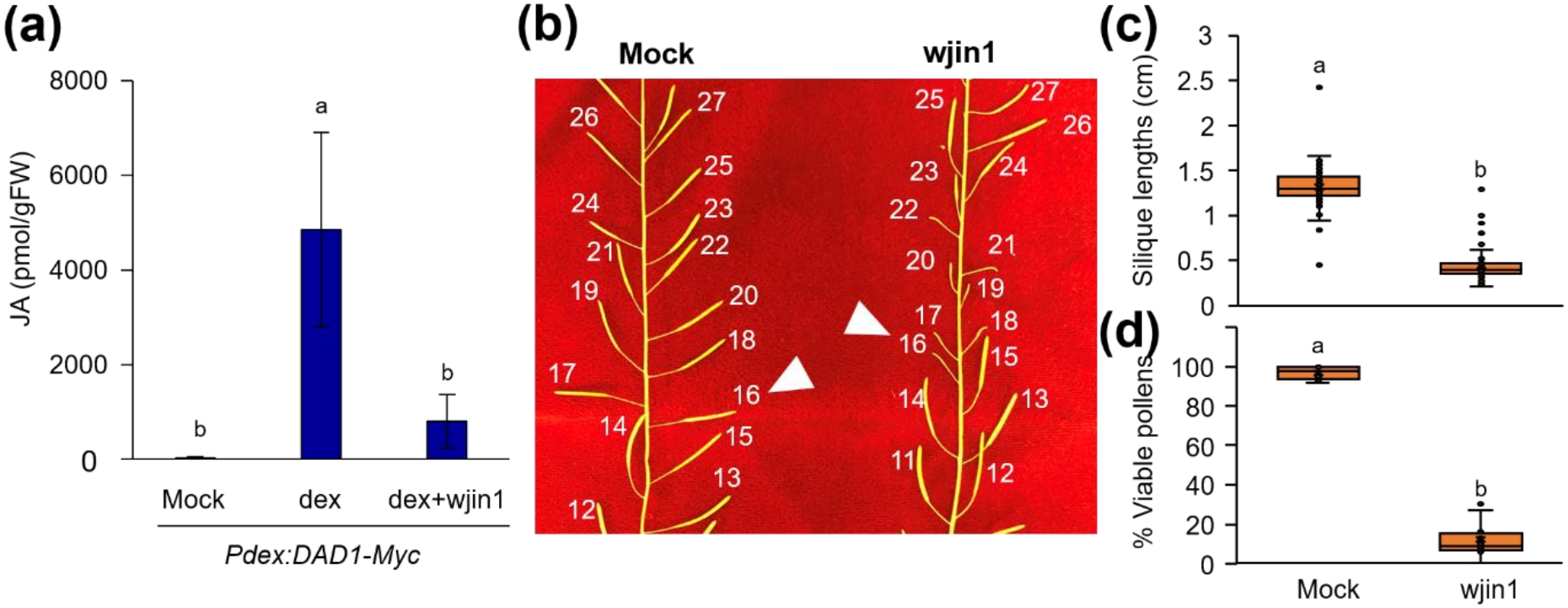
Inhibitory effects of wjin1 on *DAD1*-induced JA biosynthesis and flower fertility. (a) JA accumulation in leaves of *Pdex:DAD1-Myc* plants treated with mock, dex, or dex+wjin1. Fully expanded rosette leaves of 30-d-old plants were sprayed with mock (water), dex (30 μM), or dex + wjin1 (100 μM) in 0.01% (v/v) aqueous Triton X-100. Samples were collected after 6 h. Data show the mean ± SD from six biological replicates. (b-c) Representative photograph (a) and length measurements (b) of Arabidopsis siliques following wjin1 treatment. The entire inflorescence of a stem from 35-d-old plant bearing approximately 15 pre-developed siliques was dipped in either mock (water) or wjin1 (100 µM) in 0.002% (v/v) Tween-20 solutions. Image was taken and silique lengths measured 10 d post treatment. Siliques were numbered from the base of the stem. Arrows indicate the first silique developed after treatment. Graphs show the data from 64 newly formed siliques. (d) Percent viability of pollen grains 12 h after treating flowers as in (b-c). Data are based on ten independent trials of 10-20 pollens per trial. Letters on graphs denote statistical significance (p < 0.05, *t*-test).

Next, a similar experiment was conducted, this time, in conjunction with wound treatment using younger (14-d-old) plants. Unlike the 30-d-old plants used above, younger *Pdex:DAD1-Myc* plants do not accumulate substantial amount of JA when treated with dex alone without wounding (Kimberlin *et al*., 2022) (Fig S3a). However, when wounded alongside dex, JA accumulated to a significantly (P < 0.05) higher level than in plants treated with dex or wounding alone, or the sum of the two treatments (Kimberlin *et al*., 2022) (Fig S3a). Importantly, wjin1 strongly inhibited this synergistic increase of JA by dex and wounding (wjin1+dex+wounding) (Fig S3a), suggesting inhibition of DAD1 by wjin1. Immunoblot analysis of protein extracts from leaves treated with either dex alone or dex+wjin1 detected similar levels of DAD1-*Myc* proteins (Fig. S3b), indicating that the reduction of JA was not due to differential DAD1-*Myc* protein abundance.

As a primary lipase required for jasmonate production in flowers, *dad1* mutant exhibits floral infertility (Ishiguro *et al*., 2001). To test whether wjin1 affects fertility, whole inflorescences were dipped in a solution containing either the mock control or wjin1, and silique development was scored ten days later. Inflorescences dipped in wjin1 exhibited several underdeveloped siliques (< 0.5 cm), compared to the mock control, which produced mostly long (> 1.0 cm) siliques (Figs. 6b and C). Pollen grains collected from wjin1-treated (12 h) flowers were predominantly stained with a dye marking nonviable cells (12% viable), compared to mock control, which mostly (97%) emitted signals for viable cells (Fig. 6d). These results are consistent with wjin1 interfering with DAD1 function.

### Wjin1 inhibits purified MBP-DAD1 enzyme activity *in vitro*

To test whether wjin1 could directly interfere with DAD1 enzymatic activity, a lipase assay was established using purified maltose binding protein (MBP)-DAD1 proteins. Incubation of MBP-DAD1 with a reaction mixture containing phospholipid substrates resulted in formation of free fatty acids (FFAs), the hydrolyzed products of phospholipids (Fig. 7a, Fig. S4a). Furthermore, when wjin1 was included, there was a dose-dependent decrease in FFA production with increasing concentrations of wjin1 (Fig. 7a). Quantitative lipase assays using GC-FID, showed steep (65%) drops in lipase activity between 20 nM and 200 nM of wjin1, reaching almost complete inhibition (3% of the maximal activity) at 2 mM wjin1 (Fig. 7b). The IC_50_ value of wjin1 inhibition of MBP-DAD1 was estimated to be 50 nM.

**Figure 7.**
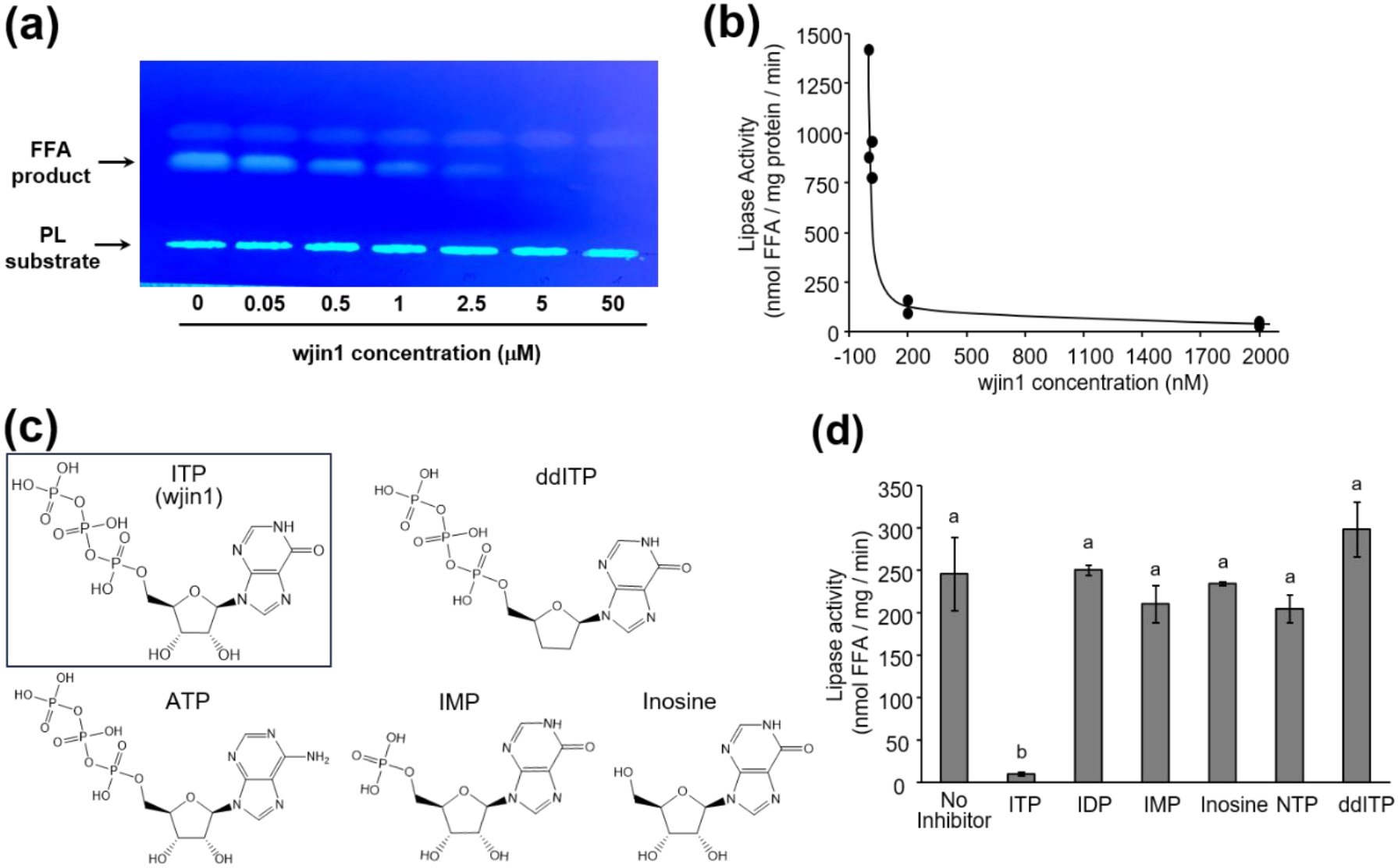
Inhibition of MBP-DAD1 activity by wjin1. (a-b) *In vitro* lipase assay using purified MBP-DAD1 with varying wjin1 concentrations. Total lipid extracts were separated by TLC using a hexane/diethyl ether/acetic acid (v/v/v=80/20/1) solvent system. Representative TLC plate stained with primuline and viewed under UV light (a). Free fatty acid (FFA) products were recovered and quantified via GC-FID (b). (c) Chemical structures of ITP (wjin1) and related compounds. (d) DAD1 lipase activity in the presence of ITP or structural derivatives. Data show the mean ± SD of three replicates. Letters denote statistical significance (p < 0.05; *t*-test).

To gain some insight into the specificity of wjin1 inhibition, other compounds structurally related to ITP, the chemical identity of wjin1, were tested for their ability to inhibit MBP-DAD1 (Figs. 6c and d). These included ATP (which has only a single substitution in the purine ring), IDP or IMP (which lacks one or two phosphate groups), and ddITP (which is missing the 2’ and 3’ hydroxyl groups in the ribose ring) compared to ITP. Interestingly, none of these compounds significantly inhibited MBP-DAD1 activity over the no-inhibitor control (Fig. 6d), suggesting specific structural requirements of the residues missing or substituted in these structural analogs compared to ITP.

### Structural modeling of wjin1-DAD1 interaction

The inhibition of MBP-DAD1 lipase activity in a cell-free system suggests direct ligand interaction. This molecular interaction was modeled using AutoDock Vina (Trott & Olson, 2010). The top-ranked three-dimensional structure of DAD1 generated by AlphaFold 3 was used (Abramson *et al*., 2024) (Figs. 8a-c). The docking box was centered on the DAD1 active site containing the catalytic triad (Ser295, Asp352, and His418) with dimensions of 34 Å × 34 Å × 34 Å, which were sufficient to encompass the surrounding binding pocket overlapping with the predicted α-LA binding site (Fig. 8c and Fig. S4b). In its lowest-energy binding conformation, the O^6^ atom of ITP was positioned within 2.6 Å from the cationic ε-amino side chain of Lys421 (Fig. 8c). The 2’-OH of ITP was oriented toward the Tyr125 phenolic hydroxyl group, which may facilitate hydrogen-bonding, while the terminal γ-phosphate oxygen sat within 2.8 Å of the Cys220 thiol group. This docking model aligned best with the key ligand requirements deduced from the *in vitro* lipase inhibition assays with the ITP derivatives (Fig. 7d). One of these three residues predicted to be involved in ITP-DAD1 interaction was tested by site-directed mutagenesis (Fig. 8d, Fig. S4c). The MBP-DAD1^K421A^ variant exhibited insensitivity to ITP inhibition, whereas two control variants (MBP-DAD1^R141A^ and MBP-DAD1^H294A^) maintained WT sensitivity relative to MBP-DAD1 (Fig. 8d), validating the functional importance of Lys421 (Fig. 8d).

**Figure 8.**
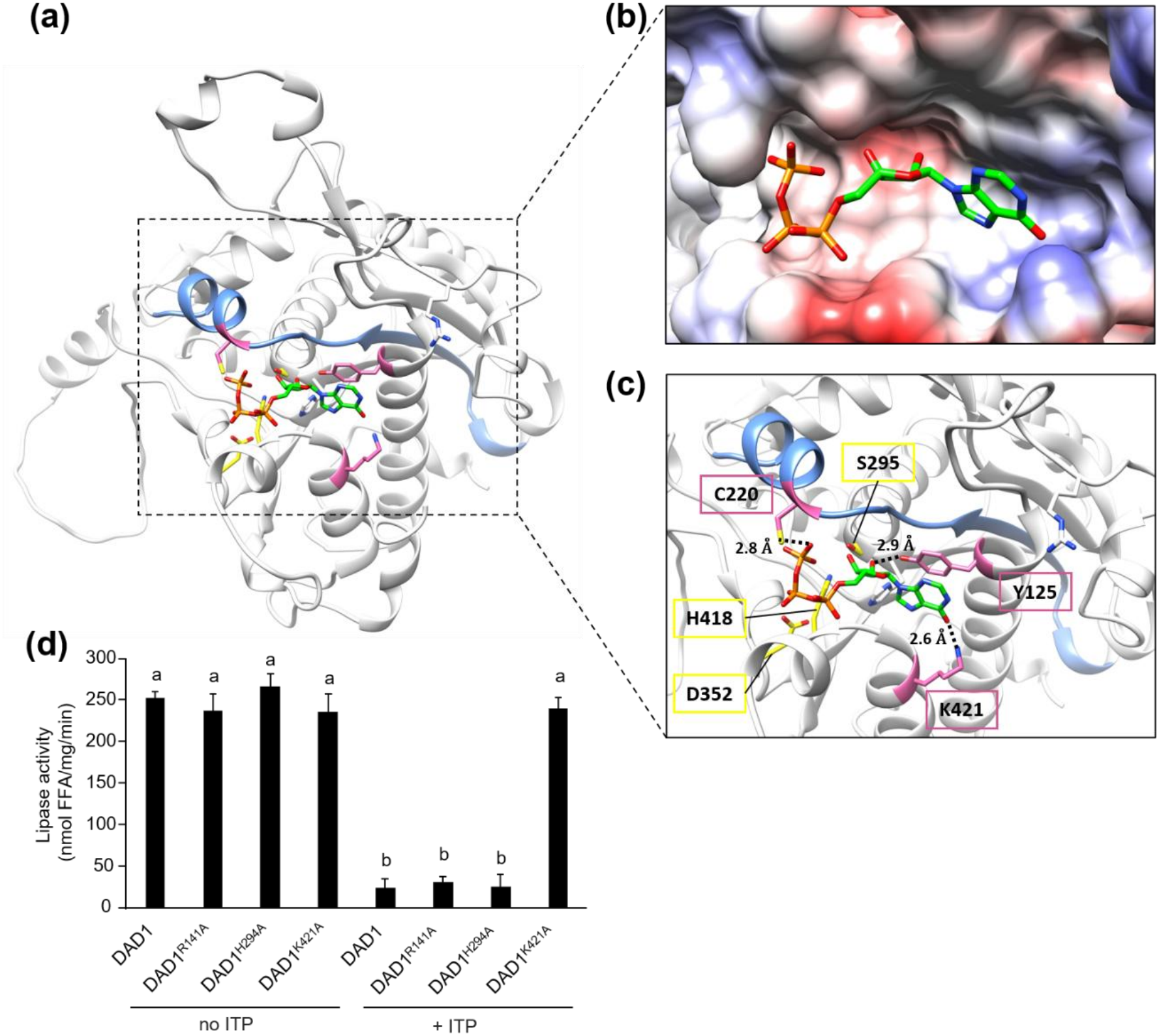
Structural modeling of DAD1-wjin1 interaction. (a) Molecular docking prediction showing ITP (wjin1) bound to a pocket near the catalytic triad (yellow) and lid domain (sky blue) of DAD1. Carbon atoms in ITP are colored green, while the side chains of the amino acids predicted to be involved in interactions are in pink. AutoDock Vina was used for molecular docking with an AlphaFold 3-generated DAD1 model, and UCSF Chimera was used for visualization. (b-c) Surface representation (b) and a magnified view of the boxed area (c) highlighting key residues predicted to interact with ITP. The surface representation is colored by Coulombic potential (blue, positively charged; red, negatively charged; white, hydrophobic). Amino acid residues of the catalytic triad or those involved in ITP binding are annotated within yellow or pink boxes, respectively, with distance measurements indicated. (d) The lipase activity of DAD1 and its mutated variants in the presence or absence of ITP. Data show the mean ± SD of three replicates. Letters denote statistical significance (p < 0.05; *t*-test).

## Discussion

Wjin1 inhibited wound responses without other evident pleiotropic responses. While comprehensive testing of all plant responses is unfeasible, wjin1 did not cause noticeable positive or negative effects across the multiple plant processes we evaluated, including growth under standard conditions over a five-week period, marker gene induction in response to pharmacological treatments of five major hormones including IAA, GA, ABA, SA and ACC, salt, or drought stresses. Plant immunity against pathogenic bacteria was also unaffected. However, wjin1 exerted strong inhibitory impacts on wound-responsive gene transcription, growth inhibition, trichome biogenesis, and resistance to insect herbivory.

The specificity of the response to wjin1 application is somewhat surprising given its chemical identity, ITP, which could potentially disrupt molecular processes involving nucleic acids, including transcription and translation (Simone *et al*., 2013; Straube *et al*., 2023). However, RNA-seq data displayed minimal global transcript changes wjin1 treatment short-term (<2 h). Even insect larvae reared on a diet containing wjin1 did not show any obvious defect in growth or development (over a 7-day period). The lack of non-specific interference with nucleic acid metabolism by wjin1 may be due to the activity of INOSINE TRIPHOSPHATE PYROPHOSPHATASE (ITPA), which hydrolyzes ITP before its incorporation and accumulation in mRNA or DNA (Simone *et al*., 2013; Straube *et al*., 2023). It could also be due to transport issues, i.e., ineffective penetration. However, wjin1 exerted strong inhibitory impacts on other processes including gene transcription (RNA-seq), growth inhibition, trichome biogenesis, fertility, jasmonate synthesis, and resistance to insect herbivory. These robust phenotypes support the successful delivery across membranes likely facilitated by various non-specific nucleotide transporters (Winkler & Neuhaus, 1999; Girke *et al*., 2014).

RNA-seq results indicate that wjin1 inhibited 74% of upregulated and 90% of downregulated wound-responsive genes. These values align closely with estimates that 60-80% of wound-responsive genes in Arabidopsis leaves depend on the jasmonate signaling pathway (Reymond *et al*., 2004; Pauwels *et al*., 2009; Hickman *et al*., 2017). Although absolute numbers can vary due to inherent experimental variables (e.g., variations based on treatment dosages, durations, sampling times, environmental conditions, developmental stages, cell types, or threshold selection), our observed 70-90% inhibition of wound-responsive genes largely aligns with the previously estimated number of jasmonate-regulated genes among wound-responsive genes (Reymond *et al*., 2004; Pauwels *et al*., 2009; Hickman *et al*., 2017).

Wound-elicited jasmonate production was strongly inhibited by wjin1 while the conversion of exogenously applied α-LA to jasmonate remained uninterrupted, placing the wjin1-targeted step upstream of α-LA production. We demonstrated that DAD1 can be inhibited by wjin1 both *in planta*, using an inducible DAD1-expressing line, and *in vitro*, using a lipase assay with purified MBP-DAD1 (Figs. 6 and 7). We recognize that DAD1 may not be the only PLA1 inhibited by wjin1 because multiple PLA1s contribute redundantly to the α-LA release from membranes for jasmonate biosynthesis in wounded leaves (Ishiguro *et al*., 2001; Hyun *et al*., 2008; Ellinger *et al*., 2010; Wang *et al*., 2018; Morin *et al*., 2023). Therefore, it is likely that other PLA1s are also inhibited, especially given strong reduction in endogenous jasmonate levels in wounded leaves (Fig. 5).

The candidate wjin1-binding sites predicted by molecular docking simulation lie within a pocket surrounding the catalytic triad (Fig. 8). This interaction model fits the structural features of ITP identified through ITP structural variants to be essential for its inhibitory activity (Fig. 7). Consistently, an Ala substitution at Lys421 of DAD1 resulted in a loss of its inhibition by ITP. The other two predicted interacting residues, Tyr125 and Cys220, remain to be verified experimentally.

## Perspectives

Chemical effectors that elicit or inhibit specific responses are valuable tools for basic research and agriculture (Park *et al*., 2009; Ma *et al*., 2018). They complement genetic approaches by bypassing limitations such as lethality, infertility, or developmental issues caused by genetic alterations, while also overcoming gene redundancy. In addition, chemical effectors offer precise spatial and temporal control and can be applied to genetically intractable organisms. However, they face constraints, including patchy or incomplete responses, and a tendency to induce side effects. Alongside wjin1, jarin-1 and its derivatives have been identified as specific inhibitors of jasmonate biosynthesis (Meesters *et al*., 2014; Zeng *et al*., 2023). These compounds target JAR1, which catalyzes the final step of conjugating JA with an amino acid, primarily isoleucine, to produce bioactive jasmonates (Staswick & Tiryaki, 2004). Together, the scientific community now possesses two potent small-molecule inhibitors, each targeting the first and last steps in JA-Ile biosynthesis.

## Acknowledgments

We acknowledge the MU Small Molecules MS Lab and the Advanced Light Microscopy Core for assistance with instrumentation, and Dr. Kamal Singh for generously providing ddITP.

## Author Contributions

AJK conceived the original research plans. AJK and SM designed experiments. SM, MDM, LJC, SAM, and XX performed experiments with SM conducting most experiments. LJC and WG provided pathogen assay. SAM and DKA provided GC-FID analysis. XX and XZ provided computational docking analysis. All contributed to analyzing the data. SM and AJK wrote the article with contributions by all listed authors.

## Data availability

All data in this study are included in the article and/or in the Supporting Information. Raw RNA-seq data will be deposited in the NIH Sequence Read Archive (SRA) upon manuscript acceptance, as with previous studies (Kimberlin *et al*., 2021).

