## Supporting Information for "Wjin1 interferes with the wound response and jasmonate biosynthesis in Arabidopsis and inhibits DEFECTIVE IN ANTHER DEHISCENCE 1"

**Email:** kooaj@missouri.edu


**This PDF file includes:**
Figures S1 to S4
Tables S1

**Other supporting materials for this manuscript include the following:**

XLSX Tables S2 to S3

### Figures

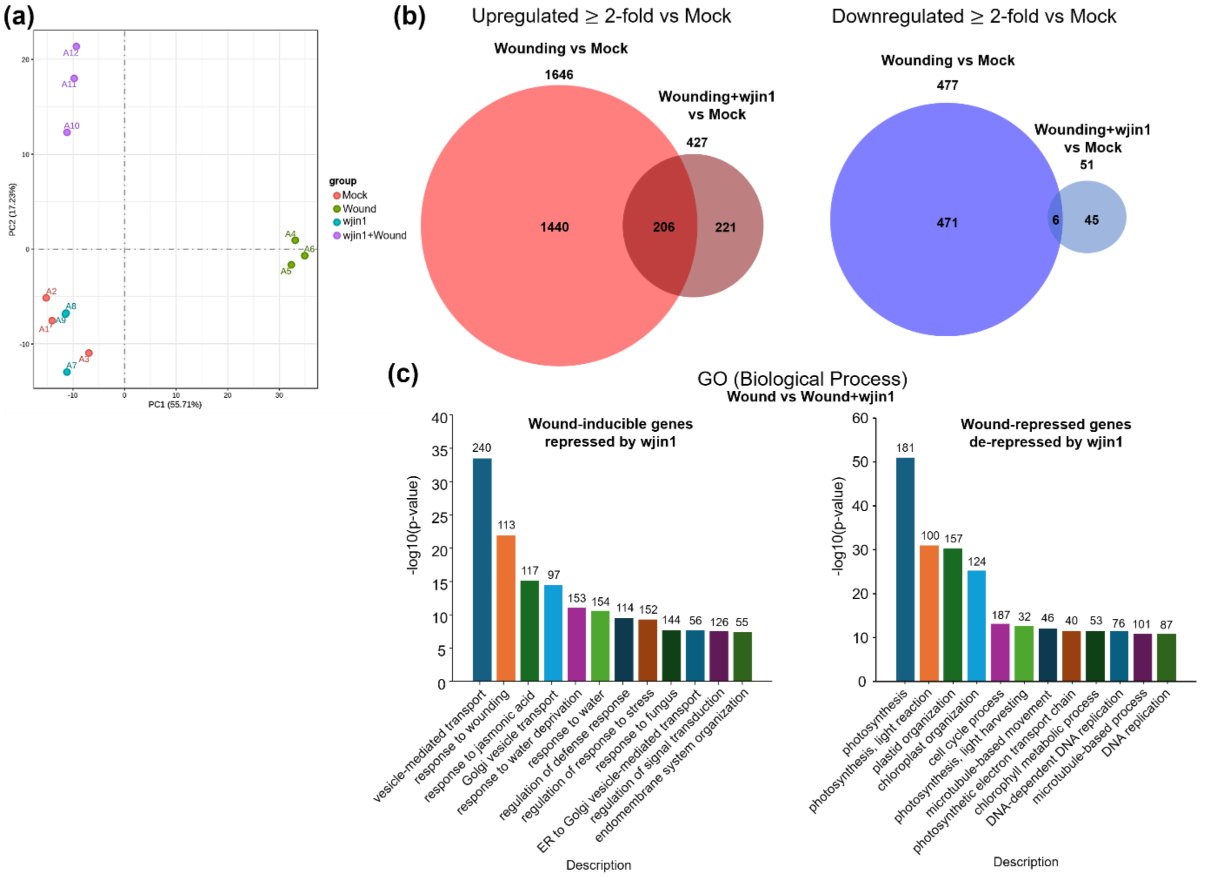


**Figure S1. Suppression of wound-inducible gene expression by wjin1.** (a) Principal component analysis of RNA-seq data from 14-day-old Arabidopsis seedlings treated with mock, wound, wjin1, or wound + wjin1. A1-A12 indicate three biological replicates from each treatment groups denoted by distinct colors. (b) Venn diagrams showing number of genes upregulated (FC $\geq 2$, $p < 0.05$) or downregulated (FC $\leq 0.5$, $p < 0.05$) by wounding in the presence or absence of wjin1 compared to the mock control. (c) GO analyses of genes differentially expressed between ‘wound’ and ‘wound+wjin1’ treated samples. Top twelve most significantly enriched GO categories in the biological process for wound-inducible (left) and wound-repressed (right) genes are plotted. Numbers above bar graphs indicate counts of genes.

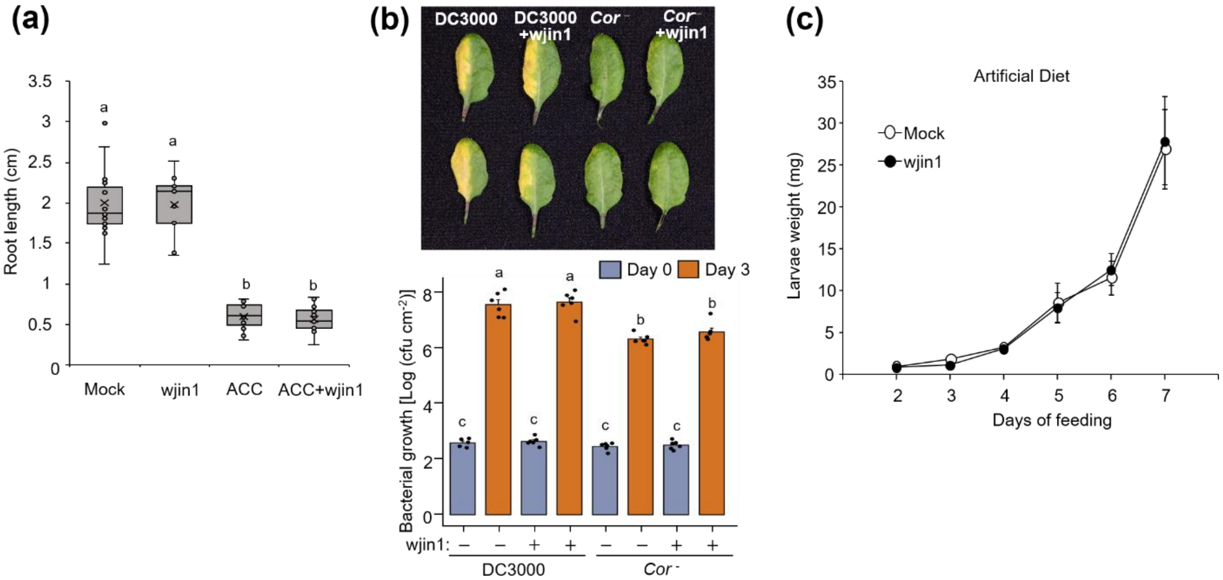


**Figure S2. Effects of wjin1 on plant responses to ACC and bacterial pathogens, and on insect growth.** (a) Root lengths of 8-d-old Arabidopsis seedlings grown vertically on solid LS media containing mock (water), wjin1 (100 μM), ACC (1 mM), or wjin1+ACC. Data are from nine plants, and the letters denote statistical significance ($p < 0.05$; *t*-test). (b) Representative disease symptoms (top) and bacterial growth (bottom) on WT Arabidopsis leaves challenged with *Pseudomonous syringae* pv. *tomato* (Pst) DC3000 or *Pst* DC3000 $cor^-$ with or without wjin1. Twenty-day-old plants were foliar sprayed with mock (water) or wjin1 (100 μM) in 0.001% Tween-20 solution immediately before syringe-infiltration with $10^6$ (top) or $5 \times 10^4$ (bottom) colony-forming units (CFU) $mL^{-1}$ of bacteria. In top panel, only half-leaves were infiltrated. Graph shows mean ± SD from three samples each of two biological replicates at each time point. Letters indicate statistical significance (*t*-test; $p < 0.05$). (c) Weight measurements of *S. exigua* larvae grown on artificial diet with or without 100 μM wjin1. Weights were determined every day for six days from day 2 of hatching. Data are mean ± SD (n = 10).

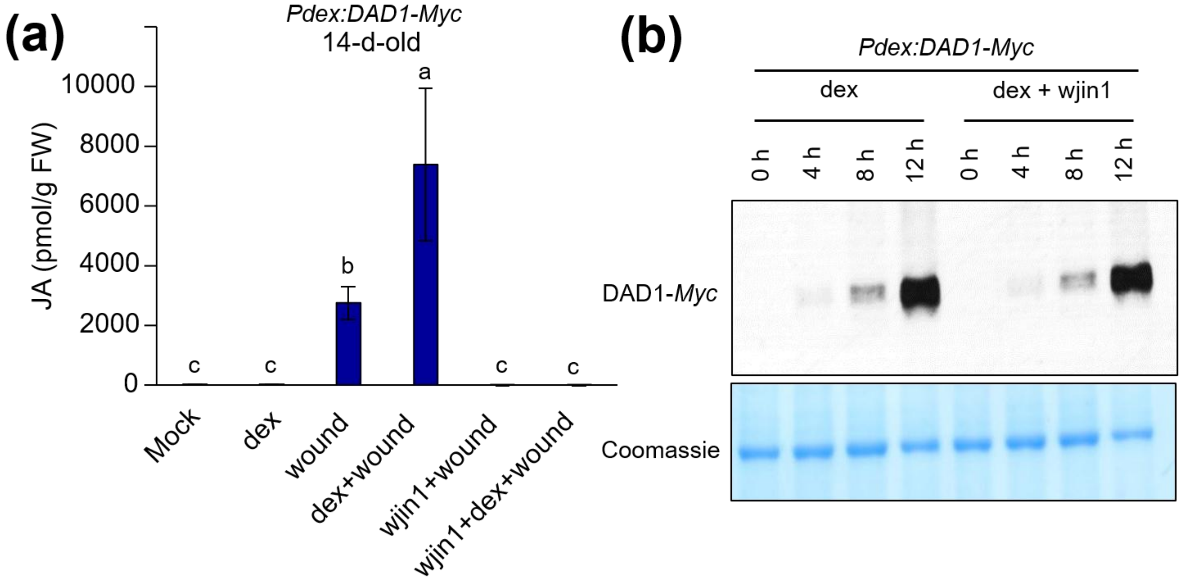


**Figure S3. Effects of wjin1 on DAD1 function and protein stability.** (a) JA levels in *Pdex:DAD1-Myc* plants treated with dex, wound, or dex+wound with or without wjin1 in the displayed combinations. Plants (14-d) grown on solid media were fully immersed in solutions containing mock (water) or dex (30 μM) with or without wjin1 (100 μM) in 0.01% (v/v) Triton X-100 solutions for 6 h. Solutions were removed and plants wounded for 2 h. Data represent means ± SD from four biological replicates. Letters above graphs denote statistical significance ($p < 0.05$; *t*-test). (b) Immunoblot of DAD1-*Myc* accumulation in *Pdex:DAD1-Myc* plants. Fourteen-day-old plants were fully immersed in solutions containing dex with or without wjin1 for the indicated durations. DAD1-*Myc* protein was probed with commercial α-*Myc* antibody. Coomassie staining shows protein loading.

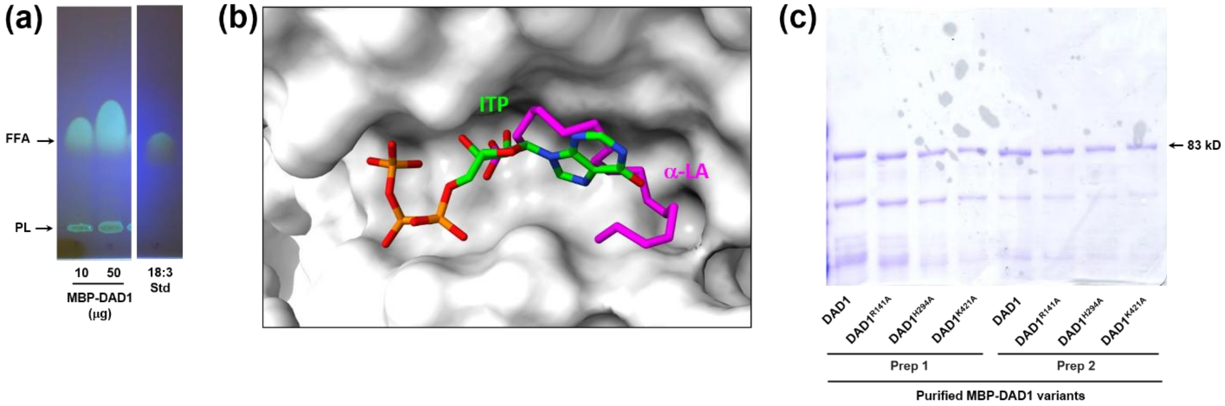


**Figure S4. *In vitro* lipase activity of MBP-DAD1 and molecular docking of ITP and α-LA to DAD1.** (a) TLC separation of *in vitro* lipase assay products using purified MBP-DAD1 proteins and phospholipid (PL) substrates. A hexane/diethyl ether/acetic acid (v/v/v=80/20/1) solvent system was used, and the TLC plate was stained with primuline and imaged under UV light. The a-LA (18:3) standard run on the same TLC plate indicates free fatty acid (FFA) migration. (b) Predicted binding modes of ITP and α-LA occupying an overlapping binding pocket in DAD1 shown in gray surface representation. AutoDock Vina was used for molecular docking with an AlphaFold 3-generated DAD1 model, and UCSF Chimera was used for visualization. (c) SDS-PAGE gel stained with Coomassie blue with purified MBP-DAD1 and MBP-DAD1 variants. Two separate preparations are shown.

### Tables

**Table S1.** Primers used in this study.

| Use | Primer name | Primer sequences (5'–3') |
| --- | --- | --- |
| Vector Constructs | | |
| *MBP-DAD1* | DAD1ΔTP_BamHI F | <u>GGATCC</u>GTTTCCACTTCCCGACCAC |
| | DAD1_SalI R | <u>GTCGAC</u>TCATCTATGGAGAACTCTCCG |
| $MBP\text{-}DAD1^{R141A}$ | R141dad1q5fw | CGGGACATGCGCATTTCCGAGGAG |
| | R141dad1q5rv | TAGGTTGGAGAGGAAG |
| $MBP\text{-}DAD1^{H294A}$ | H294dad1q5fw | GATAACCGGTGCAAGCCTCGGCG |
| | H294dad1q5rv | GTTACACTTAACGGCTC |
| $MBP\text{-}DAD1^{K421A}$ | K421dad1q5fw | TCATGAGCTGGCAACGTATTTACATTTG |
| | K421dad1q5rv | CACGTGGCCACATTG |
| qRT-PCR and RT-PCR | | |
| *ACT8* | rt ACTIN8 F | GAGACAACTTACAACTCGATC |
| | rt ACTIN8 R | CTGTGGACAATGCCTGGAC |
| *DAD1* | DAD1qPCRF | ATCGTGAACTCCGACGACGTCATCAC |
| | DAD1qPCRR | CTCTGAATGGACACGTGGAGCTCAC |
| *JAZ7* | JAZ7qPCRF | CGACTTGGAACTTCGCCTTCTTA |
| | JAZ7qPCRR | ACATCTCTACTCGCTAGCGATAG |
| *OPR3* | rt OPR3 F | GCATGGAAGCAAGTTGTGGAAG |
| | rt OPR3 R | CGAGGTTTCGGGTACTTCACG |
| *IAA5* | rt IAA5 F | TCCGCTCTGCAAATTCTGTTCG |
| | rt IAA5 R | ACGATCCAAGGAACATTTCCCAAG |
| *GASA6* | GASA6_fw | GAGGACAATGCACAAGGAGAT |
| | GASA6_rv | CTTGTTTGTTGCCGTACGTGCCT |
| *RAB18* | RAB18_fw | AGTCTGGTCAAGCTCAAGCGATGG |
| | RAB18_rv | CCACCGGGAAGCTTTTCCTTGATC |
| *WRKY70* | WRKY70_qpcrfw | AGATCGGAGACGTGTACTATAG |
| | WRKY70_qpcrrv | CTTGGGTATACTTGTGTGTGCAT |

| | | |
|---|---|---|
| *ERF1* | ERF1_qpcrfw | TTGTGGCGTTGAAGAGGAAAC |
| | ERF1_qpcrrv | GTACTGTTCTCCCAAATCCTC |
| *ICS1* | ICS1_qpcrfw | GTCTTGGGGCATTGATCTATG |
| | ICS1_qpcrrv | CCTGTAGAGATGTTGTTGCTTC |
| *ACO2* | ACO2_qpcrfw | GATGGTGACTGGATTGATGTTC |
| | ACO2_qpcrrv | GTTGAGTCACCACACGGTG |
| *NHX1* | NHX1qpcrFW | CGAGTACGATAACTGTCTGTC |
| | NHX1qpcrRV | GATTTTGGGGTGTTGTCATCAG |
| *bZIP17* | bZIP17qpcrFW | CTGGCTCTGCTGATACTCTG |
| | bZIP17qpcrRV | TTGGTAGCTGCAGGAATGATG |
